# Dynamic Neural Plasticity and Brain Network Reorganization in Music and Braille Training Using Graph Theoretical Analysis

**DOI:** 10.64898/2026.12.27.776283

**Authors:** Camille Chu, Hamed Honari, David Hong

## Abstract

The brain is known to reorganize its networks in response to stimuli such as training-based learning. However, the impacts of specific learning modalities on whole-brain topology are less widely understood. In this study, we present a novel longitudinal analysis of fMRI data from the LEARNING BRAIN dataset (Olszewska et al. 2026a) across three training conditions: cross-modal Braille reading (n = 16), within-modality piano training (n = 24), and Control with no targeted training (n = 17). Functional connectivity matrices were calculated using the Schaefer 456 atlas to create networks at various densities based on proportional thresholds. Global measures of network topology and regional nodal betweenness were calculated. We conducted longitudinal comparisons between the groups from the baseline time point to the end of training. Our findings revealed that, relative to the Control group, piano training was associated with lower normalized clustering and small-worldness, and longer characteristic and normalized path length in the network topological change analysis. However, these effects were not detected by the primary linear mixed model. Comparatively, Braille training did not differ from the Control group on global measures. However, a significant difference emerged between the Music and Braille groups in characteristic and normalized path length. These results suggest that within-modality sensorimotor training may be associated with less locally segregated and more widespread network organization, while cross-modal Braille learning may be associated with more localized changes. At the regional level, no nodes survived correction, though several nominal nodes emerged. We performed an exploratory brain-behavior analysis which nominally linked regional reorganization to Braille reading performance. Thus, graph theoretical analysis applied in this context offers a valuable, task-independent approach to examine learning-induced plasticity in different types of skills. By distinguishing how distinct learning modalities reorganize brain networks, this approach may, in the long term, help inform how training-based interventions are matched to different patterns of reorganization.

## Introduction

The human brain demonstrates a remarkable capacity to reorganize in response to skill learning, known as experience-dependent neuroplasticity (Kleim & Jones 2008). These changes are increasingly understood to extend beyond local networks and shape large-scale functional brain topology (Bassett & Sporns 2017). A central question in systems neuroscience is how neural network organization is reshaped during skill acquisition, and whether different forms of learning reorganize this structure in distinct ways. Graph theoretical analysis provides a distinct framework for addressing this question, by quantifying how learning modality impacts integration and segregation of networks (Bullmore & Sporns 2009; Rubinov & Sporns 2010).

Music training has emerged as an especially valuable model for examining neuroplasticity because it requires coordination across sensory, motor, and cognitive networks (Herholz & Zatorre 2012). Recent longitudinal studies employing whole-brain linear models have shown that piano training is associated with functional activation of sensorimotor systems over time (Olszewska et al. 2023; Olszewska et al. 2024a; Olszewska 2024b; Olszewska et al. 2025). These training-related changes were observed in cortico-cerebellar motor network, which supports the coordination and timing of movement, and in auditory-motor integration areas, responsible for linking sound with motor actions (Olszewska et al. 2024a; Olszewska et al. 2025). Most notably, piano training induces dynamic neuroplasticity of bimanual coordination circuits without significantly changing auditory processing, pointing to domain-specific effects rather than general changes (Olszewska et al. 2025).

In comparison, Braille reading offers a complementary model of skill acquisition that involves cross-modal plasticity, linking tactile and visual systems, compared to sensorimotor coordination in music training. Learning Braille requires establishing novel connections between tactile input and linguistic information, which reorganizes how visual processing regions interact with somatosensory cortex (Gaca et al. 2025). In sighted individuals learning Braille, the visual word form area (VWFA) in the fusiform gyrus, typically involved in processing written words, can reorganize to process tactile input. The brain’s capacity for this cross-modal reorganization demonstrates integration of the visual and tactile processing pathways (Gaca et al. 2025). Notably, sighted adults learning Braille have shown enhanced visual cortex activity during tactile reading and strengthened connectivity between visual and somatosensory cortices (Siuda-Krzywicka et al. 2016). At the whole-brain level, a study of congenitally blind individuals observed that greater Braille proficiency and earlier Braille acquisition were associated with reduced structural-functional decoupling (Jiao et al. 2025). Additionally, compared with sighted controls in the study, early-blind individuals showed reduced functional connectivity between the occipital cortex (the brain’s primary visual processing region) and three other systems: parietal somatosensory cortex (processes touch), frontal motor cortex (controls movement), and temporal multisensory cortices (integrates information across the senses). However, earlier and more extensive Braille practice was associated with stronger connectivity between these regions (Liu et al. 2007). Despite these findings, examining comparable network-level reorganization in sighted adults learning Braille, and contrasting it with within-modality skill learning, remains less understood.

Despite these advances in understanding skill learning with music and Braille, prior analyses of the LEARNING BRAIN dataset (Olszewska et al. 2026a) utilized task-based general linear models (GLMs) and network-level functional connectivity (FC) approaches. These analyses focused on the sensorimotor network in the music training group (Herman et al. 2023) and activation in expected regions during music and motor tasks using GLMs (Olszewska et al. 2025). While standard seed-based FC approaches are valuable for examining specific local networks or predefined areas, they do not characterize topological properties of the whole-brain graph (e.g. segregation, integration, hubs).

We applied graph theory to the LEARNING BRAIN dataset to characterize whole-brain functional network organization. By representing brain regions as nodes and functional connections as edges, this approach quantifies both global network architecture (through measures such as clustering, characteristic path length, and modularity) and local connectivity patterns (through node-level measures such as betweenness centrality). While graph theory analysis of resting-state fMRI is well-established (Achard et al. 2006; Bullmore & Sporns 2009; Rubinov & Sporns 2010; Wang et al. 2010), to our knowledge it has not been used to directly compare cross-modal and within-modality learning - specifically, music and Braille. Using resting-state fMRI from this dataset, we compared longitudinal network reorganization in three groups: Music training, Braille reading, and Control with no targeted training.

Notably, graph theory measures have been shown to track skill learning. During motor sequence tasks, flexibility of network structure predicts subsequent learning (Bassett et al. 2011), and extended practice causes greater autonomy of sensorimotor systems where reduced engagement of frontal and cingulate control regions predicts differences in learning rate (Bassett et al. 2015), and motor training produces long-term reorganization of fronto-parietal resting-state connectivity (Taubert et al. 2011). Thus, the computational approach we employ is particularly well-suited to capture distributed, whole-brain reorganization in music and Braille training.

Here, we ask whether cross-modal Braille and within-modality piano training induce distinct patterns of whole-brain graph network measures, and whether each differs from the changes over an equivalent time period in an untrained Control group. Although both forms of training are known to engage sensorimotor cortex and may appear similar under regional analysis, we expected their effects on underlying network topology to diverge, according to the specific demands of what is being learned. Specifically, we hypothesized that Braille training, which has been shown to couple visual (fusiform/VWFA) and somatosensory systems, would increase network integration, reflected in shorter characteristic path length and reduced modularity. In contrast, we hypothesized that piano training, which improves coordination in the sensorimotor system, would increase segregation as reflected in greater modularity and stronger within-network connectivity. At a regional level, we also expected training-related changes in nodal centrality within circuits implicated in each skill. Finally, in an exploratory analysis, we examined whether the magnitude of network reorganization in Braille learners related to behavioral improvement in Braille reading. By characterizing training-induced plasticity effects at the network level with graph theoretical approaches, this study provides a novel exploration of how distinct learning modalities impact whole-brain functional architecture.

## Methods

### 2.1 Overview of Dataset

Data was derived from the LEARNING BRAIN dataset (doi:10.18112/openneuro.ds007022.v1.1.0), a longitudinal study on neural plasticity dynamics in Braille and music training (Olszewska et al. 2026a). This dataset is composed of 60 healthy, right-handed female students (age range 18-24, M = 21.07, SD = 1.44) stratified into three groups: tactile Braille learning (n=17), intensive musical training (n=24), and a Control group undergoing no targeted training (n=19). Participants were examined through functional magnetic resonance imaging (fMRI) across 6-7 time points and assessed for behavioral performance for 3 time points. The study time points are: 1 week before training, training onset, 1 week of training, 6 weeks of training, 13 weeks of training, end of training, and 2-3 months following the completion of training. Additional fMRI data included multiple task-based paradigms (lexical decision, six-dot, play music, passive music listening, finger-tapping). For the present study, only resting-state fMRI data was used.

### 2.2 Experimental Design of Dataset

Piano participants underwent a 26-week piano training course consisting of biweekly 45-minute classes and approximately 4 hours of weekly practice at home. The curriculum involved learning eight pieces of progressive difficulty and mastering technical fundamentals. Musical notation reading was excluded to avoid language-related confounds. Braille participants completed a 6-7 month tactile reading course including 9 instructor-led sessions and approximately 52.5 hours of self-directed practice with progressively introduced letters and symbols. Both training structures were designed to induce domain-specific neuroplastic changes through intensive, systematic skill acquisition.

### 2.3 Demographic Information

Demographic information, including age, sex, handedness, and number of known foreign languages, was recorded for each participant. Descriptive statistics for the original sample (prior to exclusion based on motion or other quality control criteria) are summarized in Table 1. According to an analysis performed on participants of the Control and Braille groups, no statistically significant differences in age (t (34.77) = *—*0.33; p = 0.75; d = *—*0.11) and number of known foreign languages (t (30.90) = *—*0.59; p = 0.56; d = *—*0.19) were observed between these two groups (Gaca et al. 2025). Nonetheless, we accounted for age and framewise displacement (head motion in scanner) as covariates in the linear mixed model (Section 2.8.2).

**Table 1:**
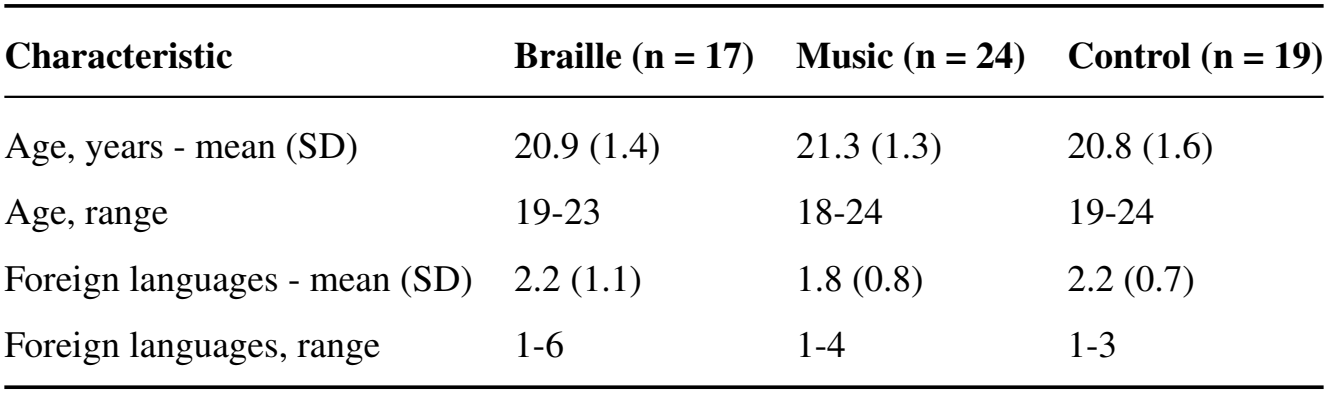
Demographic information of participants, prior to exclusion based on quality control criteria. Age and the number of known foreign languages are shown by group as mean (SD) and range. All participants are female and right-handed.

| **Characteristic** | **Braille (n = 17)** | **Music (n = 24)** | **Control (n = 19)** |
|---|---|---|---|
| Age, years - mean (SD) | 20.9 (1.4) | 21.3 (1.3) | 20.8 (1.6) |
| Age, range | 19-23 | 18-24 | 19-24 |
| Foreign languages - mean (SD) | 2.2 (1.1) | 1.8 (0.8) | 2.2 (0.7) |
| Foreign languages, range | 1-6 | 1-4 | 1-3 |

### 2.4 fMRI Data Acquisition

Neuroimaging data was acquired on a 3-Tesla Magnetom Trio scanner with a 32-channel head coil. Resting-state functional images were collected using an echo-planar imaging pulse sequence: repetition time (TR) = 1550 ms, echo time (TE) = 30.4 ms, flip angle (FA) = 56°, 60 axial slices, voxel size = 2.5 *×* 2.5 *×* 2.5 mm isotropic. High-resolution anatomical images were acquired at the end of each scanning session with a 1 *×* 1 *×* 1 mm isotropic resolution in the sagittal orientation. Each resting-state run consisted of 387 volumes (10 minutes). Two BOLD runs were acquired per subject.

### 2.5 fMRIPrep Pre-Processing

Preprocessed fMRI data from the OpenNeuro dataset had undergone standard fMRIPrep, including motion correction, field unwarping, spatial normalization to MNI152NLin2009cAsym space, bias field correction, and brain extraction (Olszewska et al. 2026b). Only template-space data were available. Initial data screening identified one participant from the Control group without resting-state data which was therefore excluded from all further analyses.

### 2.6 XCP-D Post-Processing

We applied additional post-processing to the fMRIPrep outputs using eXtensible Connectivity Pipeline-DCAN (XCP-D) version built with Nipype 1.10.0 (Mehta et al. 2024). The XCP-D pipeline included performing functional denoising, spatial smoothing, despiking to remove artifacts, and temporal filtering. The parameters used included: bandpass filter = 0.01 *—* 0.08 *Hz*, 36P, smoothing = 6 mm, framewise displacement threshold = 0.3 mm. The following default atlases for XCP-D were applied to the data: Glasser (360 parcels), Gordon (333 parcels), Schaefer (156-1056 parcels at multiple resolutions), Tian subcortical.

The XCP-D outputs included the functional outputs (denoised BOLD data, parcellated time series, functional connectivity matrices), resting-state metrics and anatomical derivatives (regional homogeneity maps, amplitude of low-frequency fluctuations, anatomical T1w structural images mapped into MNI space), and quality control reports (framewise displacement and registration metrics, noise confound summaries).

### 2.7 Quality Control

Following XCP-D processing, quality control was performed, involving motion censoring with a 50% threshold where participants with more than 50% of volumes exceeding the 0.3 mm FD threshold were excluded from downstream analyses. This step led to the removal of two participants (one Control, one Braille) due to excessive motion that did not survive high-motion outlier scrubbing. The final sample of participants analyzed consisted of 57 participants: Braille (n=16), Music (n=24), and Control (n=17). The linear mixed model included all participants with at least one analyzed session (n=57). The network topological change analysis, which required data at both the baseline (TP2) and end-of-training (TP6) sessions, was restricted to the 54 participants with usable data at both time points: Braille (n=16), Music (n=23), Control (n=15). Head motion characteristics of the analyzed sample, including framewise displacement and retained scan time by group and session, are summarized in Supplementary Figure S1.

### 2.8 Graph-Based Connectivity Analysis

To characterize whole-brain network organization and capture both local connectivity and global architecture changes in different training types, a graph-based analysis of FC was implemented using the Schaefer 2018 atlas with 456 regions of interest (4S456Parcels) as the resolution appropriately balances spatial specificity and detail with statistical power. The atlas’ parcels are derived from resting-state FC and mapped onto established large-scale functional networks, allowing findings to be interpreted within recognized and substantiated systems (Schaefer et al. 2018). For sensitivity analyses, Schaefer 156 and 256 parcellations (Schaefer et al. 2018) and the Gordon parcellation (Gordon et al. 2016) were used to benchmark statistical power relative to ROI number. Because the Gordon atlas does not include subcortical or cerebellar parcels, it was only used for global analyses and not for exploratory regional analyses.

Analyses examined two time points: baseline (ses-0/TP2, at the onset of training) and end of training (ses-4/TP6, week 26), to capture the cumulative effects of skill acquisition while maximizing the time between measurements. TP2 represents the pre-training state before any training-induced plasticity. TP6 represents the ending of training after 26 weeks of intensive practice. FC matrices derived from XCP-D were extracted for TP2 and TP6, and organized into pairwise comparison groups: Braille vs. Control, Braille vs. Music, Music vs. Control. An overview of the full analysis pipeline is shown in Figure 1.

**Figure 1:**
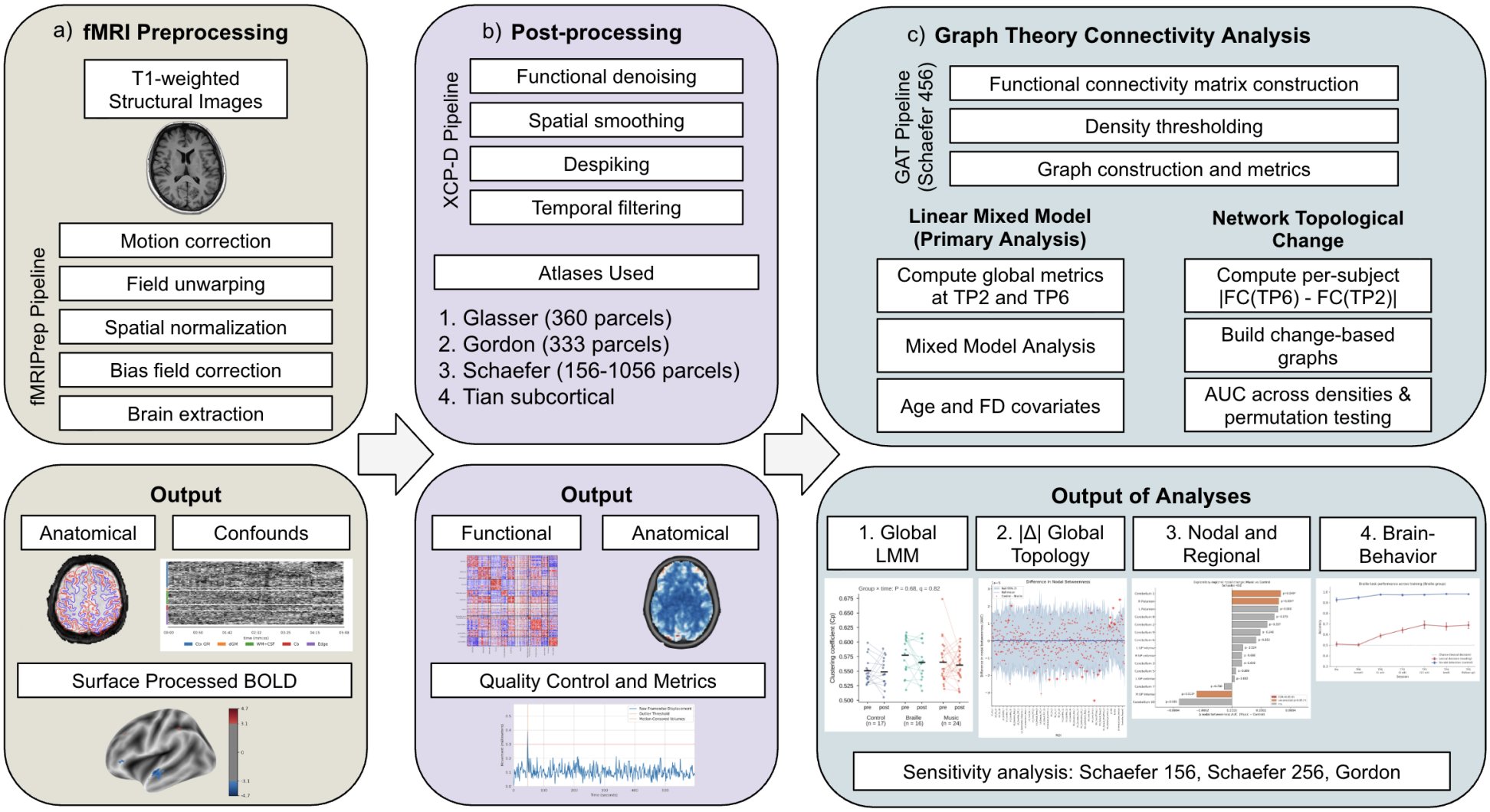
Analysis pipeline. (a) fMRIPrep preprocessing. (b) XCP-D post-processing (denoising, smoothing, despiking, filtering) and atlas parcellation, yielding functional connectivity matrices. (c) Graph theory analysis of network segregation, integration, and hubs in two complementary approaches: linear mixed model on absolute metrics and permutation test on longitudinal change (|Δ|), organized into four analyses: (1) global LMM, (2) |Δ| global topology, (3) nodal and exploratory regional analyses, and (4) brain-behavior correlation.

#### 2.8.1 Graph Construction and Network Metrics

FC matrices underwent consensus ROI masking to retain only regions with valid data across all subjects, resulting in 428-442 ROIs depending on the comparison group. Because the consensus mask and resulting *D*_min_ were computed separately for each comparison, the number of retained ROIs and integrated density range differ between comparisons. Graph construction used a density-based proportional thresholding approach with the Graph Analysis Toolbox (Hosseini et al. 2012). For the linear mixed model analysis, edge weights were the per-session FC values. For the network topological change analysis, edge weights were the absolute value of connectivity change (|Δ|) between the sessions. We identified the minimum density (*D*_min_) at which no individual subject’s network was fragmented, defined as every node having at least one connection to another node (Hosseini et al. 2012). Networks were then constructed across a range of densities from *D*_min_ to 0.45 in steps of 0.01, resulting in approximately 25-37 density thresholds per analysis.

At each density, six global network metrics were computed with a single value per metric: clustering coefficient (Cp), characteristic path length (Lp), modularity (Q), and small-world parameters (*γ*, *λ*, *σ*). Separately, regional (node-level) metrics were calculated, specifically nodal betweenness centrality. Unlike the global metrics, the regional metrics assign a separate value to each node and represent different, complementary aspects of network organization (Rubinov & Sporns 2010; Hosseini et al. 2012). The clustering coefficient (Cp) is the proportion of edges between a node’s neighbors to the maximum possible number of edges, averaged across all nodes, representing redundancy of the system. The characteristic path length (Lp) is the average shortest path length between all node pairs, where path length is defined over the graph edges, representing efficiency of global communication and functional integration. Modularity (Q) is the fraction of edges falling within communities minus the fraction expected if edges were placed at random, representing the strength of a network’s division into distinct clusters. For validation, Cp and Lp values were computed when normalized against matched random networks, defined by normalized clustering (*γ*) and normalized path length (*λ*). Small-worldness (*σ*) is the proportion of *γ* to *λ*, representing the balance between functional segregation and global integration (Lord et al. 2017). At the nodal level, betweenness centrality is the fraction of all shortest paths between node pairs that pass through a given node, representing critical hubs in the network.

We assessed longitudinal change using two approaches: a linear mixed model on the absolute global metrics as our primary analysis (Section 2.8.2), and a network topological change analysis comparing the magnitude of per-subject reorganization (Section 2.8.3). Additionally, we conducted nodal and exploratory regional analyses, as well as an exploratory brain-behavior analysis in the Braille group.

#### 2.8.2 Linear Mixed Model on Global Metrics (Primary Analysis)

Each global measure was analyzed with a linear mixed model defined by:

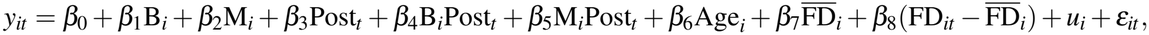

where *y_it_* is the measure of participant *i* at session *t*, B and M indicate the Braille and Music groups (Control is the reference), Post indicates the end-of-training session, and *u_i_ ∼ N* (0, *τ*^2^) is a random intercept per participant. Age was mean-centered. Mean FD was split into each participant’s average across sessions 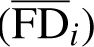 and the deviation of each session from it, which separates stable differences in motion between participants from changes between sessions. All participants with at least one analyzed run were included in the model.

The training effect is the group *×* time interaction (*β*_4_ = *β*_5_ = 0), tested with a likelihood-ratio test with 2 degrees of freedom on maximum-likelihood fits. *P* values were corrected across the six global measures with the Benjamini-Hochberg procedure (Benjamini & Hochberg 1995). Effect sizes are the interaction coefficients divided by the standard deviation of the measure across all pre-training runs, with 95% confidence intervals from the restricted-maximum-likelihood fit. The contrasts Braille vs. Control, Music vs. Control, and Music vs. Braille are reported as follow-up tests from the same model. Models were fitted with the Python module statsmodels (Seabold & Perktold 2010). Each model was fitted with four optimizers and the fit with the highest likelihood was kept, because a single optimizer can stop short of the maximum when the random-intercept variance is small. As a sensitivity analysis, we also fitted the mixed model without covariates. The results of this analysis are presented in Supplementary Figure S2.

#### 2.8.3 Network Topological Change Analysis (Secondary Analysis)

Per-subject connectivity change was calculated as Δ = FC(TP6) - FC(TP2), with edge weights defined as *|*Δ*|* to capture the magnitude of reorganization regardless of direction. At each density, the global and nodal metrics defined above were computed and summarized across the density range using threshold-independent area under the curve (AUC). For statistical rigor, groups were compared with non-parametric permutation tests (2000 iterations). This tests whether the training groups exhibited greater network plasticity than the Control. Secondary per-density analyses used Welch’s t-tests with permutation-derived p-values. Regional statistics were corrected for multiple comparisons using the false discovery rate (FDR) method. This analysis controls for pre-existing baseline differences, allowing significant results to be interpreted as distinct changes in training-induced plasticity.

#### 2.8.4 Exploratory Regional Analyses

To test for effects in regions previously established by prior music and Braille learning literature, we performed an exploratory post-hoc analysis restricted to those regional sets of nodes. For the Music comparison, we examined the basal ganglia (bilateral putamen and globus pallidus) and cerebellum, which are core components of the cortico-basal ganglia-cerebellar circuit implicated in motor-sequence learning and automaticity (Doyon & Benali 2005; Ashby et al. 2010; Tzvi et al. 2015). These two basal-ganglia nodes have been previously shown to play complementary roles. The putamen is the input structure of the basal ganglia and implicated in forming the stimulus–response associations for repeated motor actions (Ashby et al. 2010). In comparison, the globus pallidus internus is the output structure and controls the expression of consolidated motor activity (Tzvi et al. 2015). For the Braille comparison, we examined the somatomotor network, which is implicated in tactile reading reorganization (Siuda-Krzywicka et al. 2016; Matuszewski et al. 2021; Gaca et al. 2025). Nodal betweenness change was tested within each regional set and corrected for multiple comparisons across the regions in the set.

#### 2.8.5 Exploratory Brain-Behavioral Analysis

As an exploratory analysis, we related per-subject connectivity change to behavioral improvement in the Braille group (n=16). Behavioral performance data was obtained from the tactile Braille lexical decision task (LDTTactBra), which contained lexical decision (reading) and six-dot detection control conditions. For each participant, we computed behavioral change as the difference in accuracy from baseline (ses-0/TP2) to end of training (ses-4/TP6), which is the same window that was used for the connectivity change. Per-subject connectivity change was defined as the AUC (across network densities) of nodal betweenness change over the same time window, computed for the eight unique ROIs drawn from the top five nominally significant nodes of each Braille comparison (Braille vs. Control and Braille vs. Music). We then related each region’s betweenness change to behavioral change using Spearman correlations, with Benjamini-Hochberg correction applied within each comparison’s set of correlations.

## Results

### 3.1 Linear Mixed Model

In the primary linear mixed model, no global graph measure showed a significant group × time interaction. None of the six measures reached significance (all uncorrected *P ≥* 0.22; all Benjamini-Hochberg *q* = 0.82–0.95; Figure 2), indicating that neither training group differed from Control in the longitudinal trajectory of global network topology. The smallest uncorrected interaction was observed for small-worldness (*P* = 0.22) and normalized clustering (*P* = 0.31). We found a similar null result when refitting the model without age and framewise displacement as covariates (all *q* = 0.79; Supplementary Figure S2).

**Figure 2:**
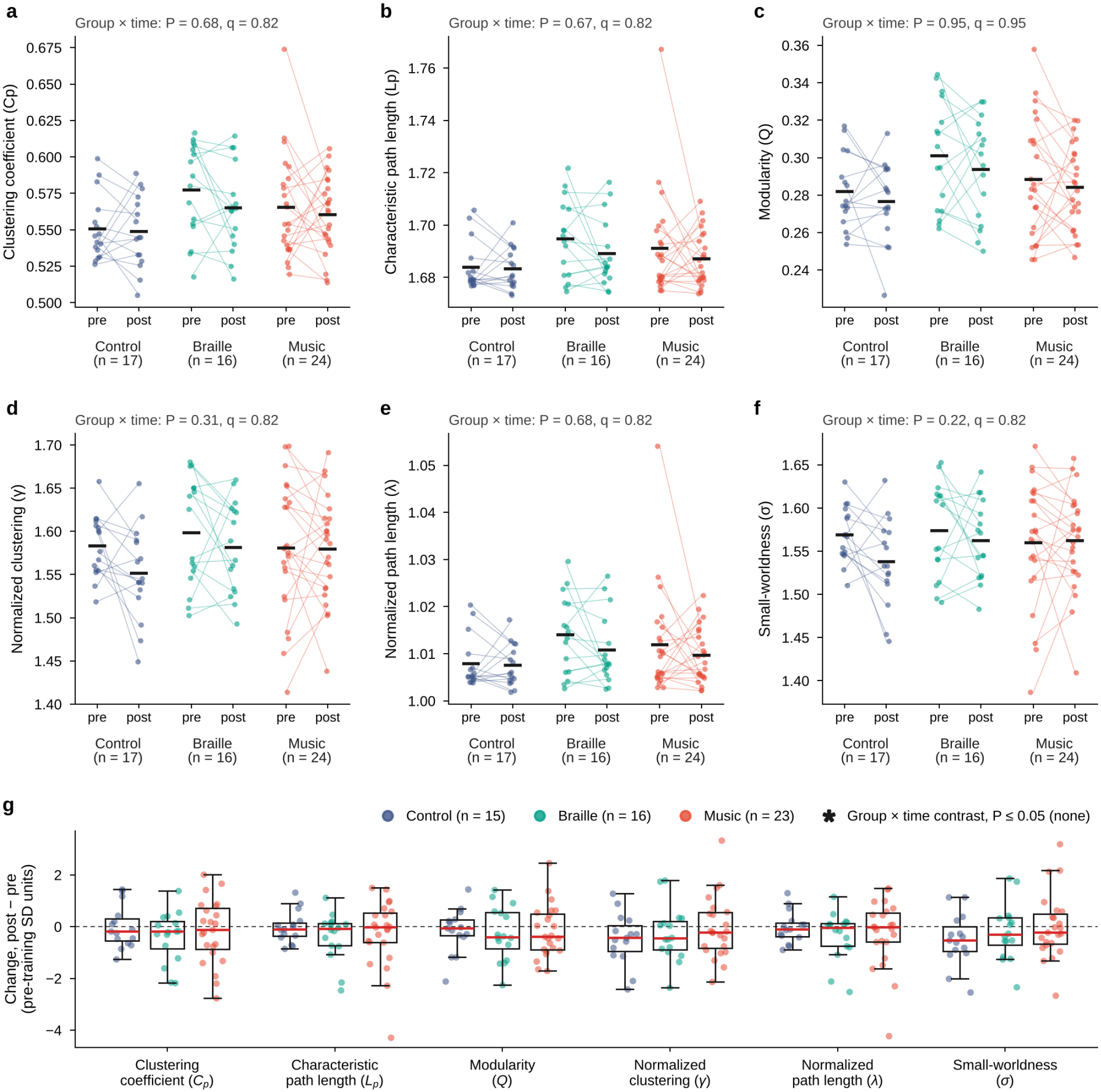
Global graph measures before and after training. (a)-(f) Clustering coefficient, characteristic path length, modularity, normalized clustering, normalized path length and small-worldness (area under the density curve from 0.21 to 0.45, divided by the range) for each run, by group and session. In these panels points represent individual runs, thin lines join the two sessions of participants and black bars display group means. P-values are likelihood ratio tests of the group *×*time interaction in a linear mixed model with age and between and within participant mean framewise displacement as covariates and a random intercept per participant; q-values are Benjamini–Hochberg corrected across the six measures. (g) Pre-to-post change of each participant with both sessions (Control 15, Braille 16, and Music 23), divided by the SD of the measure across all pre-training runs. Brackets mark pairwise group *×* time contrasts of the mixed model with P ≤ 0.05.

As a sensitivity analysis to check for robustness, we examined the group × time interaction on the six global measures through an independent post-processing pipeline (no spatial smoothing, respiratory-notch motion filtering, and censoring-based scan-time criteria) using three different parcellations (Schaefer 156, Schaefer 256, and Gordon), with and without global signal regression. No group × time interaction on global topology reached significance in any of these configurations (smallest *p* = 0.245). The full results are reported in Supplementary Figures S3, S4, and S5.

### 3.2 Network Topological Change: Music vs. Control

To complement the primary mixed model, the network topological change analysis compared the magnitude of per-subject reorganization between groups. Relative to Control, the absolute-change networks of the Music group showed significantly lower normalized clustering (*γ*) and lower small-worldness (*σ*) at the integrated AUC level (AUC permutation p = 0.008 and 0.009, respectively; FDR permutation p = 0.010 and 0.006), with significant differences across all network densities (permutation p<0.05; Table 2; Figure 3). Characteristic path length (Lp) and normalized path length (*λ*) also differed significantly at the AUC level (AUC permutation p = 0.028 and 0.023), while raw clustering (Cp) and modularity (Q) did not (AUC permutation p = 0.117 and 0.531).

**Table 2:** Longitudinal connectivity change (TP6-TP2): Music vs. Control. Group means and standard deviations per metric, with Welch’s t statistic and AUC and FDR-based permutation p-values.

| **Metric** | **Music mean** | **Music SD** | **Control mean** | **Control SD** | **Welch t** | **Welch p** | **AUC perm p** | **FDR perm p** |
|---|---|---|---|---|---|---|---|---|
| Clustering | 0.104 | 0.00346 | 0.103 | 0.00193 | 1.753 | 0.088 | 0.117 | 0.126 |
| Path length | 0.627 | 0.00117 | 0.626 | 0.00113 | 2.325 | 0.026 | 0.028 | 0.024 |
| Modularity | 0.045 | 0.00265 | 0.045 | 0.00292 | 0.646 | 0.523 | 0.531 | 0.532 |
| Gamma | 0.480 | 0.0274 | 0.501 | 0.0185 | −2.964 | 0.005 | 0.008 | 0.010 |
| Lambda | 0.358 | 0.00044 | 0.358 | 0.00035 | 2.419 | 0.020 | 0.023 | 0.024 |
| Sigma | 0.482 | 0.0282 | 0.504 | 0.0191 | −2.964 | 0.005 | 0.009 | 0.006 |

**Figure 3:**
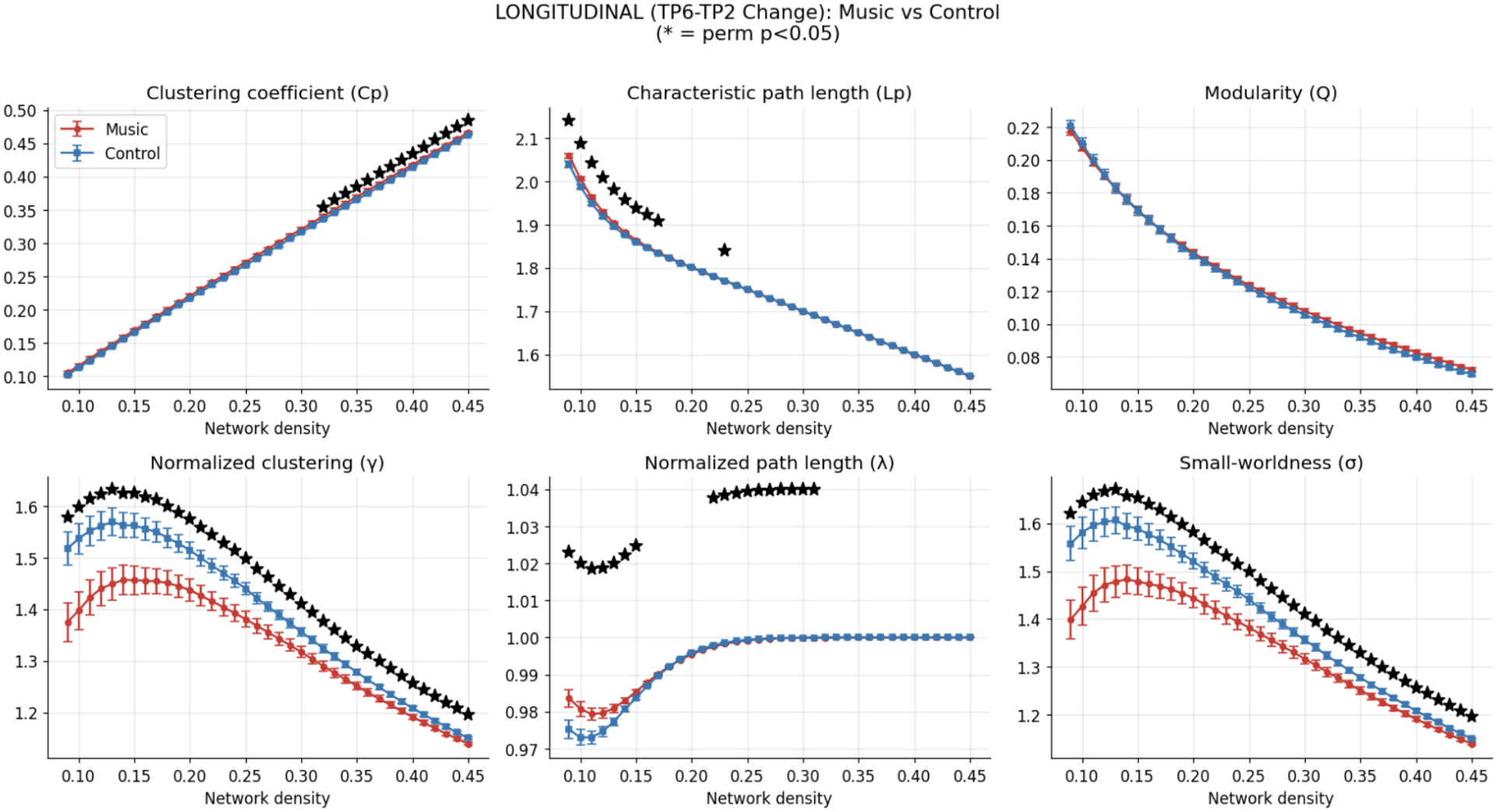
Global graph theory analysis of longitudinal connectivity change (TP6-TP2): Music vs. Control. Clustering coefficient (Cp), characteristic path length (Lp), modularity (Q), normalized clustering (*γ*), normalized path length (*λ*), and small-worldness (*σ*), plotted across network densities (0.09-0.45) for the Music (red) and Control (blue) groups. Points represent group means. Error bars represent standard error of the mean. Asterisks denote densities at which groups differ at permutation p < 0.05 (uncorrected, per-density).

At the regional level, no nodes survived false discovery rate (FDR) correction for nodal betweenness change (Figure 4; Figure 5). A subset of nodes showed nominal, uncorrected differences (permutation *p <* 0.05), with the strongest effects in the right putamen (*p* = 0.003) and a right prefrontal control node (*p* = 0.005). The most frequently represented system among the nominal regions was subcortical/cerebellar regions, followed by default-mode and prefrontal control networks (Table 3).

**Figure 4:**
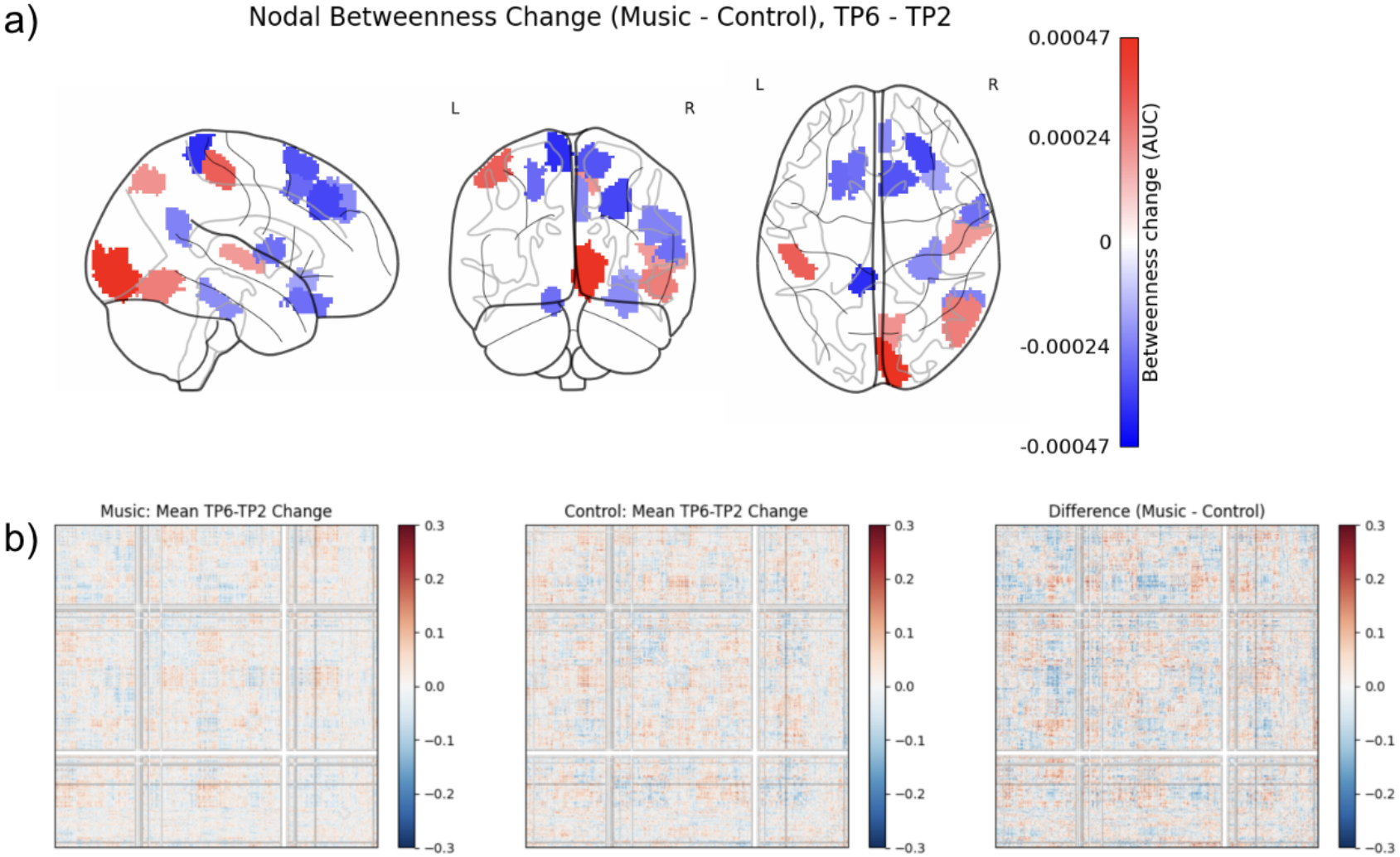
Exploratory nodal and edge-level reorganization. (a) Glass-brain projections (sagittal, coronal, axial views) of the group difference in nodal betweenness change (Music - Control), displaying nodes at uncorrected permutation p < 0.05. Warm colors indicate greater betweenness change in the Music group, while cool colors indicate greater change in Control. (b) Mean connectivity change (TP6 - TP2) matrices for the Music group (left) and Control group (center), and their difference (right) for each region. Warm cells indicate increased functional connectivity, while cool cells indicate decreased connectivity.

**Figure 5:**
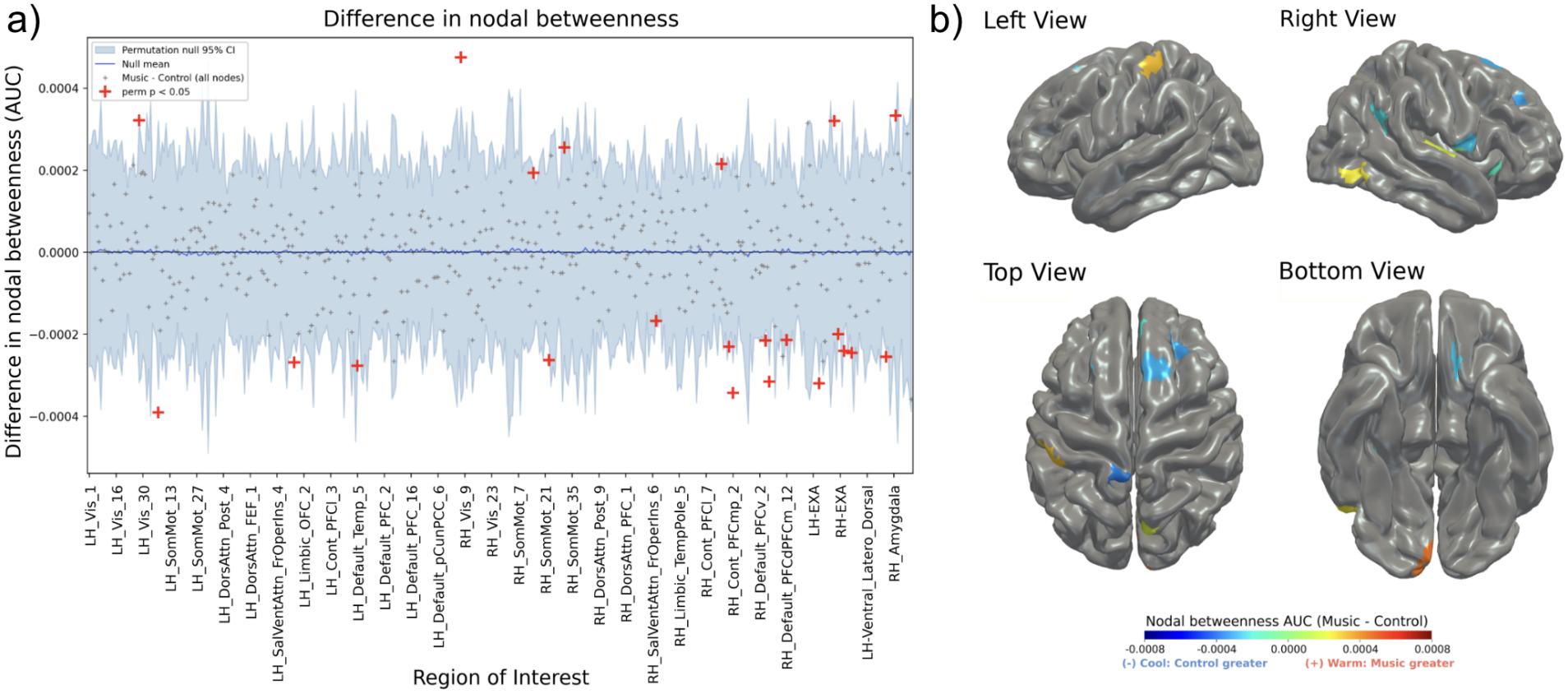
Exploratory nodal betweenness distribution of Music vs. Control (longitudinal TP6 - TP2 change). (a) Difference in nodal betweenness (area under the curve across network densities) between the Music and Control groups for all nodes (gray markers). The permutation null 95% confidence interval (shaded) and null mean (blue line) are shown. Red crosses represent nodes reaching uncorrected permutation p < 0.05. (b) Cortical surface renderings (left, right, top, bottom views) of the nodal betweenness AUC difference (Music - Control). Warm colors indicate greater betweenness in the Music group, while cool colors represent greater betweenness in Control. Subcortical and cerebellar nodes are not displayed on the cortical surface.

**Table 3:** Exploratory regional analysis of longitudinal nodal connectivity change: Music vs. Control. Regions reaching an uncorrected threshold of *p <* 0.05 are listed, ordered by the magnitude of the group difference (Δ). Positive Δ values indicate a greater longitudinal change in the Music group; negative values indicate a greater change in the Control group. Region labels follow the Schaefer 456 functional parcellation (cortical) together with subcortical/cerebellar nodes. Network abbreviations: SomMot = Somatomotor; Vis = Visual; Cont = Control; SalVentAttn = Salience/Ventral Attention; Med = Medial; FrOperIns = Frontal Operculum/Insula; PFCmp/PFCl/PFCdPFCm = subdivisions of prefrontal cortex; Temp = Temporal; Cing = Cingulate. Subcortical/cerebellar abbreviations: SNc = Substantia Nigra pars compacta; PBP = Parabrachial Pigmented nucleus; VTA = Ventral Tegmental Area.

| **Region** | **Type** | Δ **(Music - Control)** | **Uncorrected** *p* | **FDR-corrected** *p* |
|---|---|---|---|---|
| R Visual 7 | Cortical | +4.75 × 10<sup>−4</sup> | 0.008 | 0.860 |
| L Somatomotor 7 | Cortical | −3.91 × 10<sup>−4</sup> | 0.021 | 0.947 |
| R Control (PFCmp) 2 | Cortical | −3.43 × 10<sup>−4</sup> | 0.005 | 0.860 |
| Cerebellum (region 1) | Subcort./cereb. | +3.33 × 10<sup>−4</sup> | 0.039 | 0.947 |
| L Visual 28 | Cortical | +3.21 × 10<sup>−4</sup> | 0.048 | 0.947 |
| R Putamen | Subcort./cereb. | +3.20 × 10<sup>−4</sup> | 0.003 | 0.860 |
| L SNc/PBP/VTA | Subcort./cereb. | −3.20 × 10<sup>−4</sup> | 0.026 | 0.947 |
| R Default (PFCdPFCm) 3 | Cortical | −3.16 × 10<sup>−4</sup> | 0.017 | 0.940 |
| L Default (Temp) 5 | Cortical | −2.77 × 10<sup>−4</sup> | 0.038 | 0.947 |
| L Salience/VentAttn (Med) 3 | Cortical | −2.69 × 10<sup>−4</sup> | 0.014 | 0.940 |
| R Somatomotor 23 | Cortical | −2.63 × 10<sup>−4</sup> | 0.025 | 0.947 |
| R Ventral Lateral/Ventral (thal.) | Subcort./cereb. | −2.55 × 10<sup>−4</sup> | 0.036 | 0.947 |
| R Somatomotor 31 | Cortical | +2.55 × 10<sup>−4</sup> | 0.044 | 0.947 |
| R Ventral Pallidum | Subcort./cereb. | −2.46 × 10<sup>−4</sup> | 0.037 | 0.947 |
| R Globus Pallidus internus | Subcort./cereb. | −2.40 × 10<sup>−4</sup> | 0.007 | 0.860 |
| R Control (Cing) 2 | Cortical | −2.30 × 10<sup>−4</sup> | 0.042 | 0.947 |
| R Default (PFCdPFCm) 1 | Cortical | −2.16 × 10<sup>−4</sup> | 0.011 | 0.940 |
| R Control (PFCl) 15 | Cortical | +2.15 × 10<sup>−4</sup> | 0.015 | 0.940 |
| R Default (PFCdPFCm) 12 | Cortical | −2.14 × 10<sup>−4</sup> | 0.043 | 0.947 |
| R Nucleus Accumbens | Subcort./cereb. | −2.00 × 10<sup>−4</sup> | 0.048 | 0.947 |
| R Somatomotor 15 | Cortical | +1.93 × 10<sup>−4</sup> | 0.046 | 0.947 |
| R Salience/VentAttn (FrOperIns) 8 | Cortical | −1.68 × 10<sup>−4</sup> | 0.029 | 0.947 |

### 3.3 Network Topological Change: Braille vs. Control

No significant densities in the global network topology were observed between the Braille and Control groups for any metric (all AUC permutation *p >* 0.19; Table 4; Figure 6). Density curves overlapped closely across the full density range, though we observed subtle differences in certain graph metrics, such as in the normalized path length (*λ*) graph. It should be noted that with group sizes of n=16 versus n=15, achieving 80% power at *α* = 0.05 requires a large effect size (*|d| ≈* 1.05); hence, only large effects were detectable in this comparison.

**Table 4:** Longitudinal connectivity change (TP6-TP2): Braille vs. Control. Group means and standard deviations per metric are shown, with Welch’s t statistic and AUC and FDR-based permutation p-values, as in Table 2.

| **Metric** | **Braille mean** | **Braille SD** | **Control mean** | **Control SD** | **Welch t** | **Welch p** | **AUC perm p** | **FDR perm p** |
|---|---|---|---|---|---|---|---|---|
| Clustering | 0.105 | 0.00232 | 0.104 | 0.00201 | 1.336 | 0.192 | 0.196 | 0.191 |
| Path length | 0.646 | 0.00134 | 0.647 | 0.00146 | −1.161 | 0.255 | 0.258 | 0.248 |
| Modularity | 0.046 | 0.00279 | 0.047 | 0.00313 | −0.536 | 0.595 | 0.588 | 0.585 |
| Gamma | 0.510 | 0.0255 | 0.516 | 0.0205 | −0.656 | 0.517 | 0.514 | 0.533 |
| Lambda | 0.368 | 0.00056 | 0.368 | 0.00046 | −1.110 | 0.276 | 0.269 | 0.272 |
| Sigma | 0.514 | 0.0264 | 0.519 | 0.0213 | −0.595 | 0.557 | 0.555 | 0.581 |

**Figure 6:**
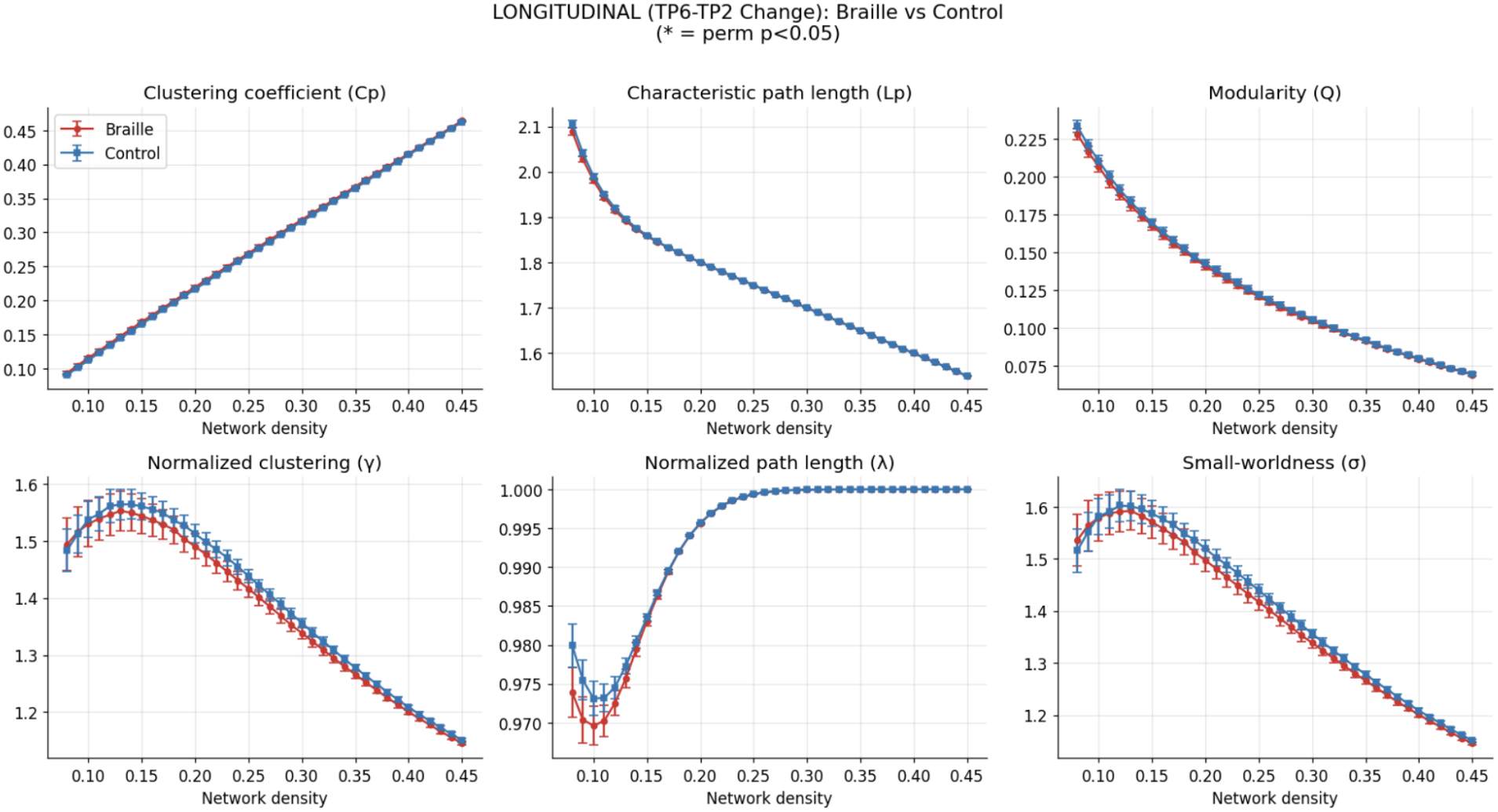
Global graph theory analysis of longitudinal connectivity change (TP6-TP2): Braille vs. Control. Metrics and conventions as in Figure 3, for the Braille (red) and Control (blue) groups.

Consistent with the absence of global topological differences, at the regional level, no nodes survived FDR correction for nodal betweenness change (Figure 7; Figure 8). Several nodes showed nominal, uncorrected differences (permutation *p <* 0.05), with the strongest effects in the right somatomotor cortex (*p* = 0.001) and left somatomotor cortex (*p* = 0.004). The most represented system was somatomotor nodes, followed by attention (salience and dorsal attention) networks (Table 5).

**Figure 7:**
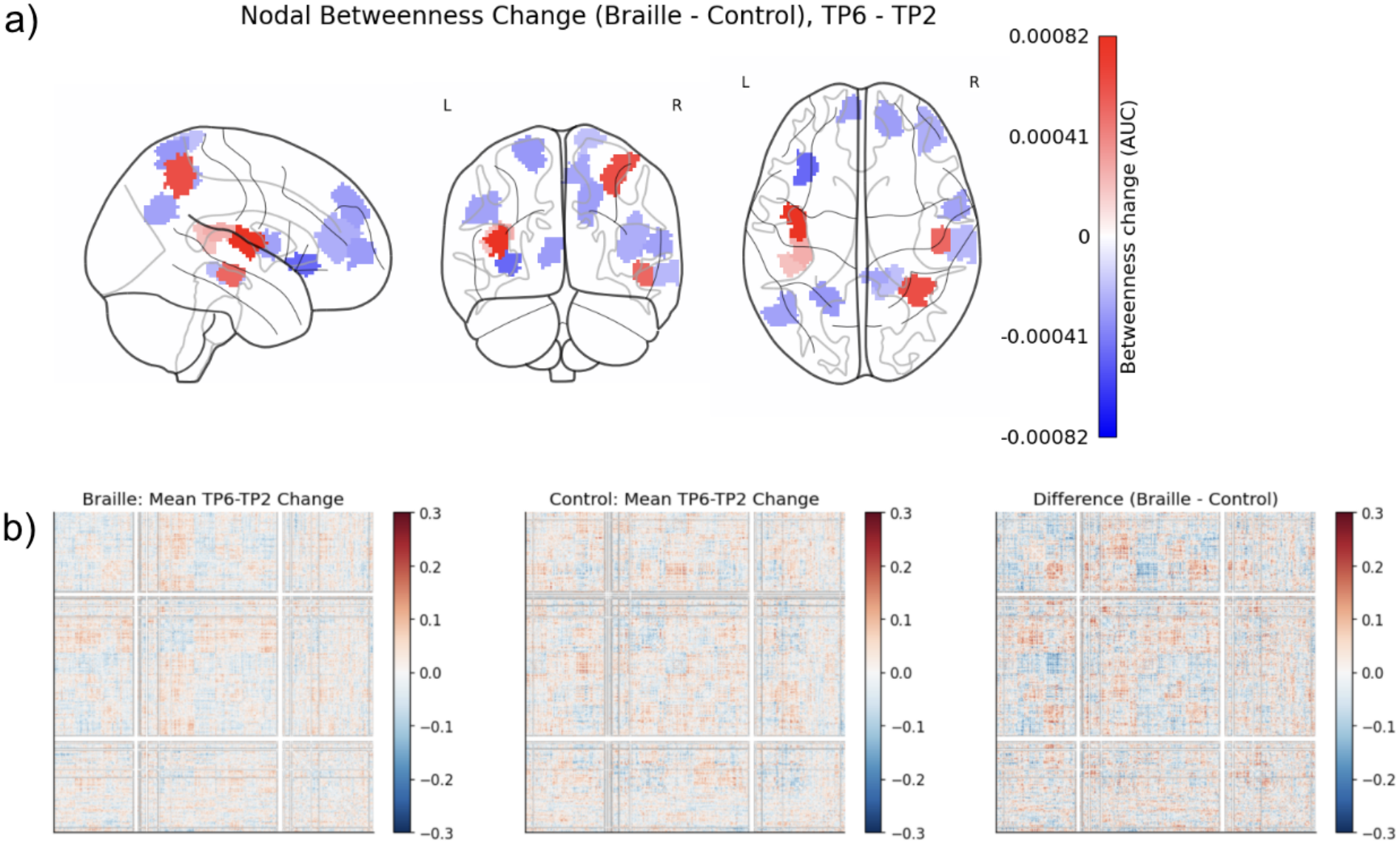
Exploratory nodal and edge-level reorganization: Braille vs. Control. Panels as in Figure 4. In (a), warm colors indicate greater betweenness change in the Braille group, while cool colors indicate greater change in Control.

**Figure 8:**
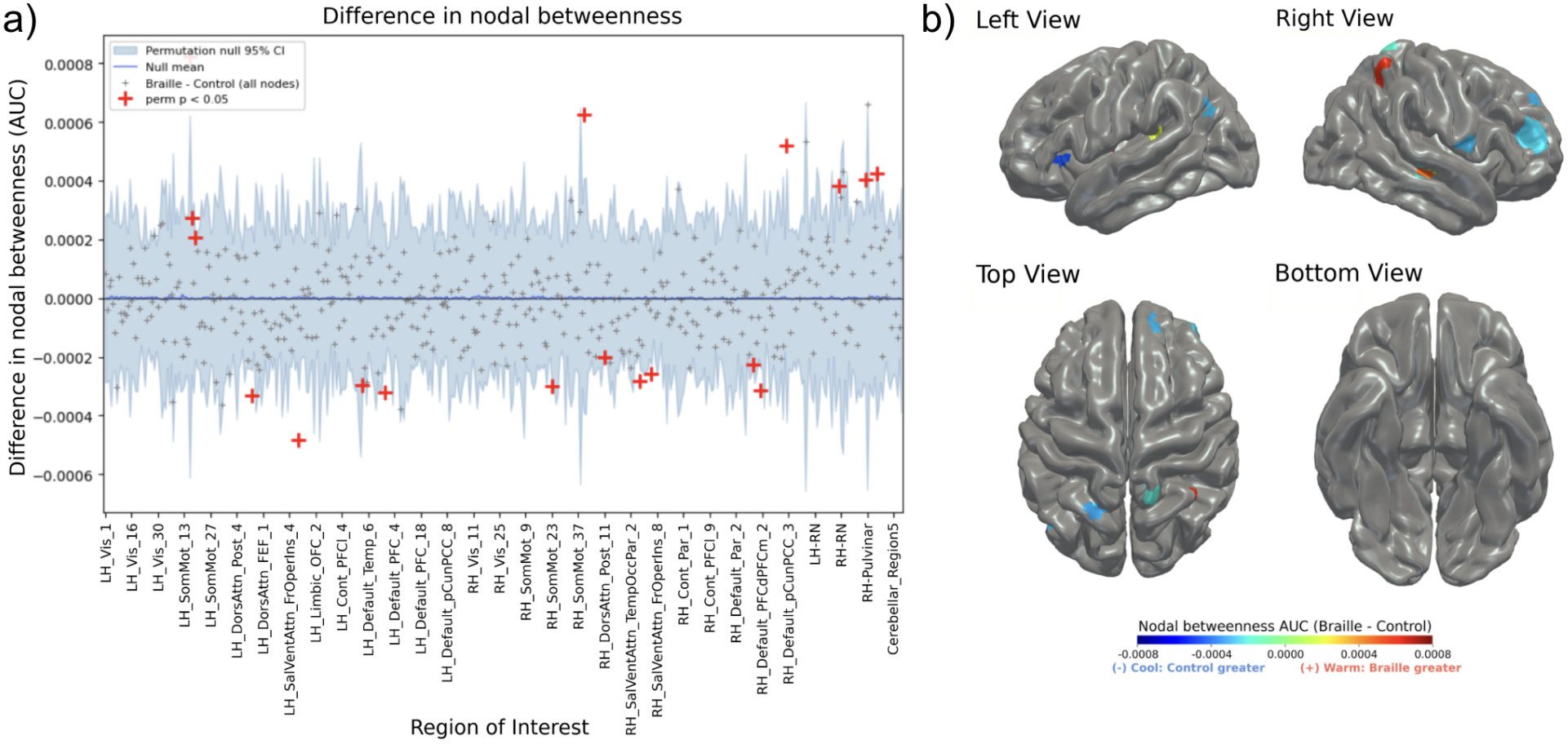
Exploratory nodal betweenness distribution: Braille vs. Control (longitudinal TP6 - TP2 change). Panels as in Figure 5, for the Braille and Control groups.

**Table 5:** Exploratory regional analysis of longitudinal nodal connectivity change: Braille vs. Control. Regions reaching an uncorrected threshold of *p <* 0.05 are listed, ordered by the magnitude of the group difference (Δ). Positive Δ values indicate a greater longitudinal change in the Braille group; negative values indicate a greater change in the Control group.

| **Region** | **Type** | Δ **(Braille - Control)** | **Uncorrected** *p* | **FDR-corrected** *p* |
|---|---|---|---|---|
| L Somatomotor 16 | Cortical | +8.21 × 10<sup>−4</sup> | 0.004 | 0.382 |
| R Somatomotor 40 | Cortical | +6.25 × 10<sup>−4</sup> | 0.001 | 0.212 |
| R Default (pCunPCC) 2 | Cortical | +5.21 × 10<sup>−4</sup> | 0.016 | 0.779 |
| L Salience/VentAttn (FrOperIns) 9 | Cortical | −4.82 × 10<sup>−4</sup> | 0.001 | 0.212 |
| R Ventral Anterior (thal.) | Subcort./cereb. | +4.24 × 10<sup>−4</sup> | 0.033 | 0.979 |
| L Ventral Lateral/Ventral (thal.) | Subcort./cereb. | +4.02 × 10<sup>−4</sup> | 0.010 | 0.607 |
| R SNc/PBP/VTA | Subcort./cereb. | +3.82 × 10<sup>−4</sup> | 0.004 | 0.382 |
| L DorsAttn (Post) 12 | Cortical | −3.33 × 10<sup>−4</sup> | 0.004 | 0.382 |
| L Default (Par) 5 | Cortical | −3.20 × 10<sup>−4</sup> | 0.012 | 0.664 |
| R Default (PFCv) 4 | Cortical | −3.14 × 10<sup>−4</sup> | 0.009 | 0.607 |
| R Somatomotor 23 | Cortical | −3.00 × 10<sup>−4</sup> | 0.047 | 0.979 |
| L Default (Temp) 1 | Cortical | −2.98 × 10<sup>−4</sup> | 0.048 | 0.979 |
| R Salience/VentAttn (TempOccPar) 7 | Cortical | −2.83 × 10<sup>−4</sup> | 0.027 | 0.979 |
| L Somatomotor 17 | Cortical | +2.74 × 10<sup>−4</sup> | 0.046 | 0.979 |
| R Salience/VentAttn (FrOperIns) 5 | Cortical | −2.57 × 10<sup>−4</sup> | 0.028 | 0.979 |
| R Default (Temp) 8 | Cortical | −2.27 × 10<sup>−4</sup> | 0.049 | 0.979 |
| L Somatomotor 19 | Cortical | +2.07 × 10<sup>−4</sup> | 0.037 | 0.979 |
| R DorsAttn (Post) 11 | Cortical | −2.01 × 10<sup>−4</sup> | 0.036 | 0.979 |

### 3.4 Network Topological Change: Braille vs. Music

The Braille and Music groups differed significantly in characteristic path length (Lp) and normalized path length (*λ*) at the integrated AUC level (AUC permutation p = 0.003 and 0.004, respectively; FDR permutation p = 0.001 and 0.002; Table 6; Figure 9). Differences in normalized clustering (*γ*) did not have AUC-level significance (AUC permutation p = 0.068), and small-worldness (*σ*) was borderline, with the AUC and FDR-based tests yielding distinct results regarding significance (AUC permutation p = 0.055; FDR permutation p = 0.045). Raw clustering coefficient (Cp) and modularity (Q) did not differ significantly (AUC permutation p = 0.660 and 0.227).

**Table 6:** Longitudinal connectivity change (TP6-TP2): Braille vs. Music. Group means and standard deviations per metric are shown, with Welch’s t statistic and AUC and FDR-based permutation p-values, as in Table 2.

| **Metric** | **Braille mean** | **Braille SD** | **Music mean** | **Music SD** | **Welch t** | **Welch p** | **AUC perm p** | **FDR perm p** |
|---|---|---|---|---|---|---|---|---|
| Clustering | 0.104 | 0.00225 | 0.104 | 0.00342 | −0.528 | 0.601 | 0.660 | 0.658 |
| Path length | 0.626 | 0.00106 | 0.627 | 0.00120 | −3.490 | 0.001 | 0.003 | 0.001 |
| Modularity | 0.044 | 0.00265 | 0.045 | 0.00269 | −1.258 | 0.217 | 0.227 | 0.234 |
| Gamma | 0.496 | 0.0238 | 0.480 | 0.0273 | 1.954 | 0.059 | 0.068 | 0.068 |
| Lambda | 0.358 | 0.00043 | 0.358 | 0.00044 | −3.155 | 0.003 | 0.004 | 0.002 |
| Sigma | 0.499 | 0.0245 | 0.482 | 0.0280 | 2.002 | 0.053 | 0.055 | 0.045 |

**Figure 9:**
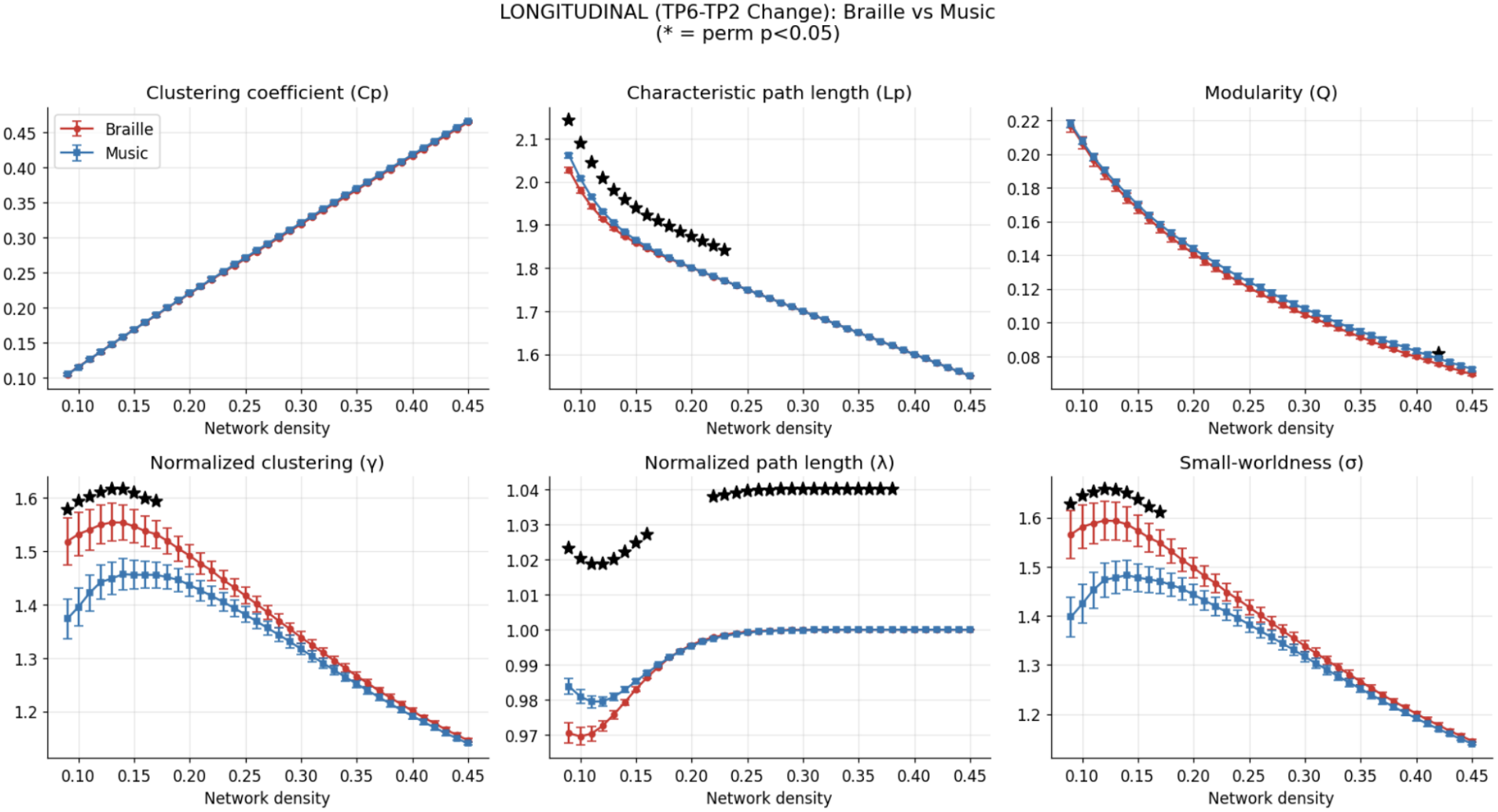
Global graph theory analysis of longitudinal connectivity change (TP6-TP2): Braille vs. Music. Metrics and conventions as in Figure 3, for the Braille (red) and Music (blue) groups.

At the regional level, no nodes survived FDR correction for nodal betweenness change (Figure 10; Figure 11). Among the nominally different nodes (uncorrected permutation *p <* 0.05), the strongest involved the left somatomotor cortex (*p* = 0.001) and right globus pallidus internus (*p* = 0.001). The most frequently represented system was subcortical/basal ganglia–thalamic regions, followed by dorsal attention and default-mode networks (Table 7).

**Figure 10:**
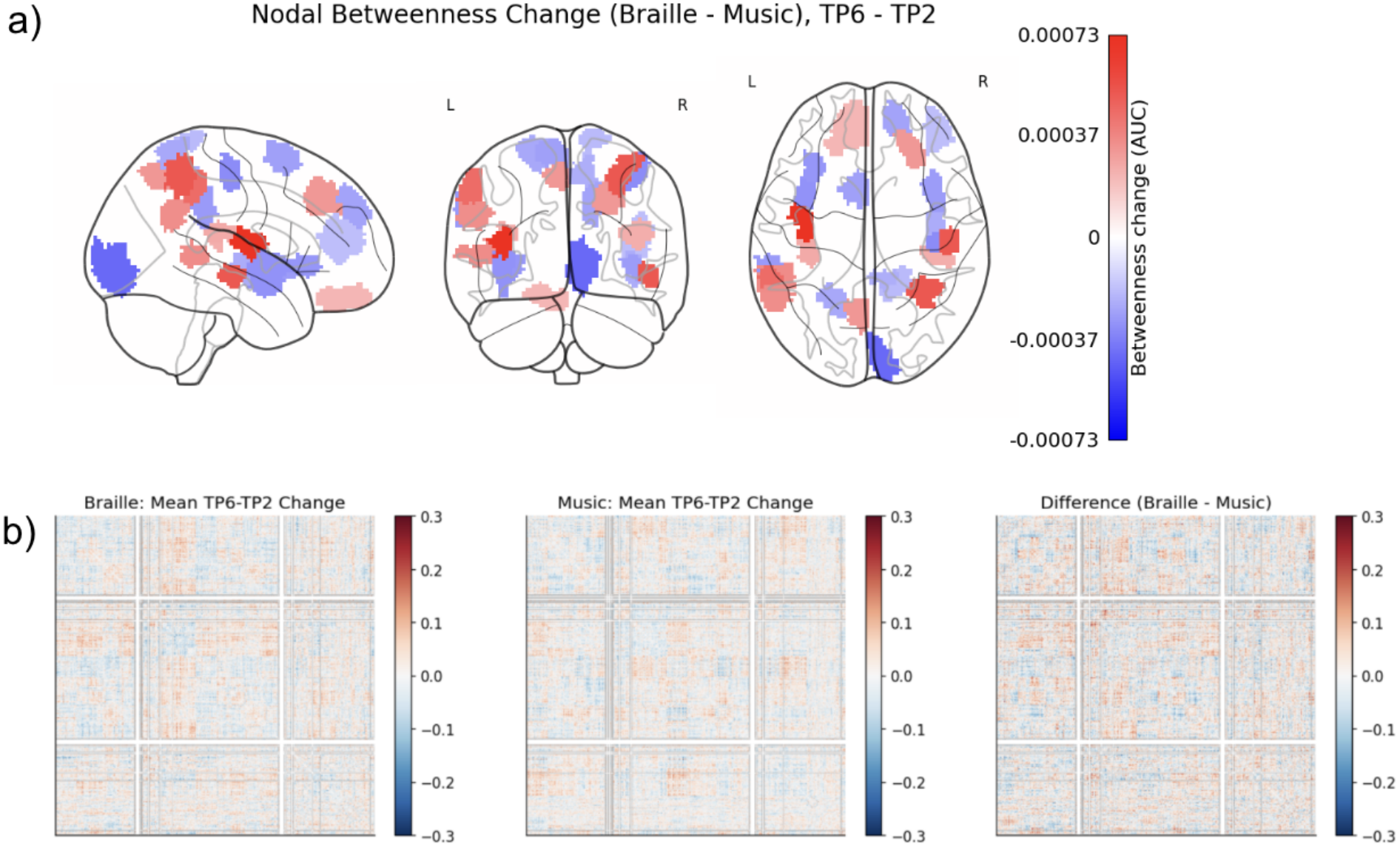
Exploratory nodal and edge-level reorganization: Braille vs. Music. Panels as in Figure 4. In (a), warm colors indicate greater betweenness change in the Braille group, while cool colors indicate greater change in Music.

**Figure 11:**
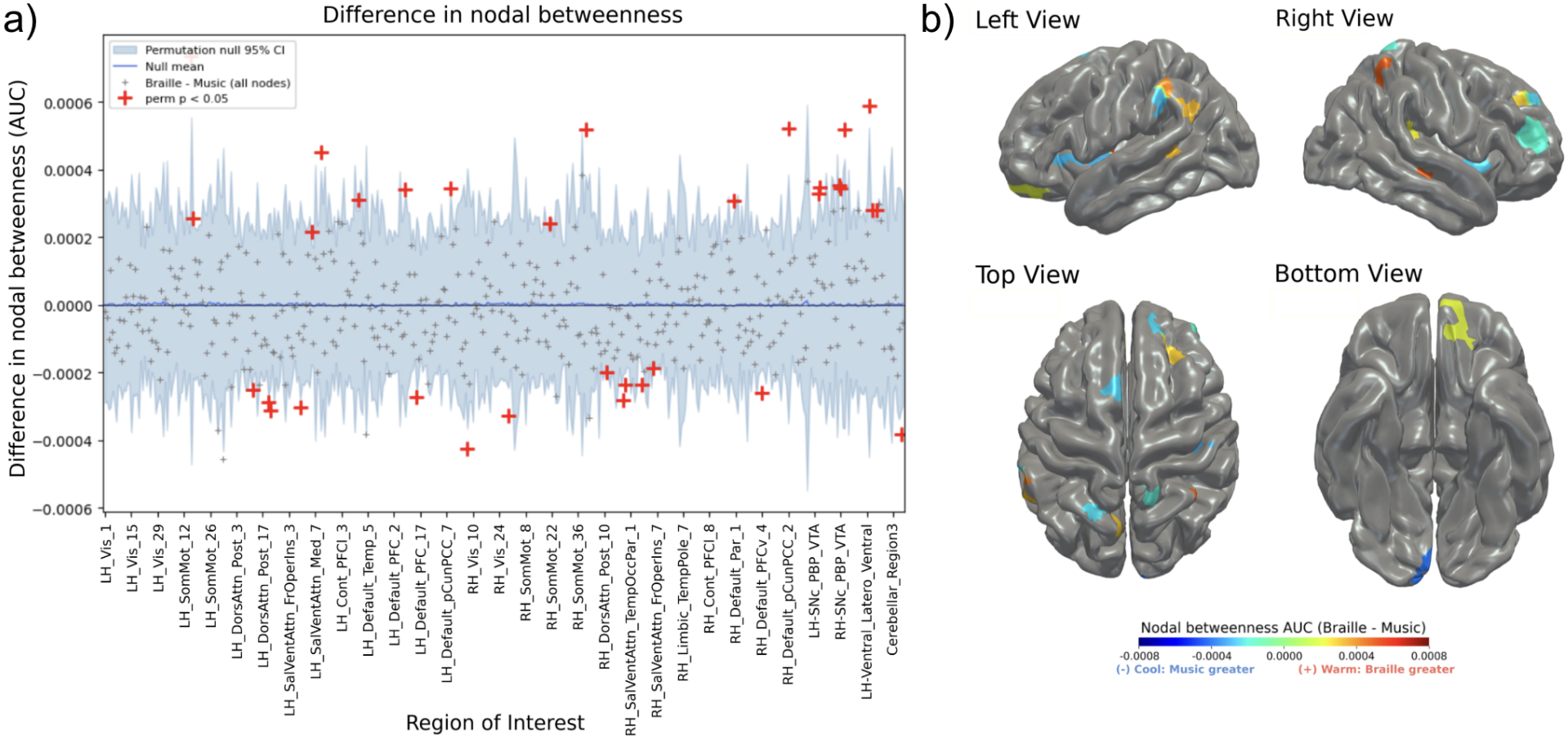
Exploratory nodal betweenness distribution: Braille vs. Music (longitudinal TP6 - TP2 change). Panels as in Figure 5, for the Braille and Music groups.

**Figure 12:**
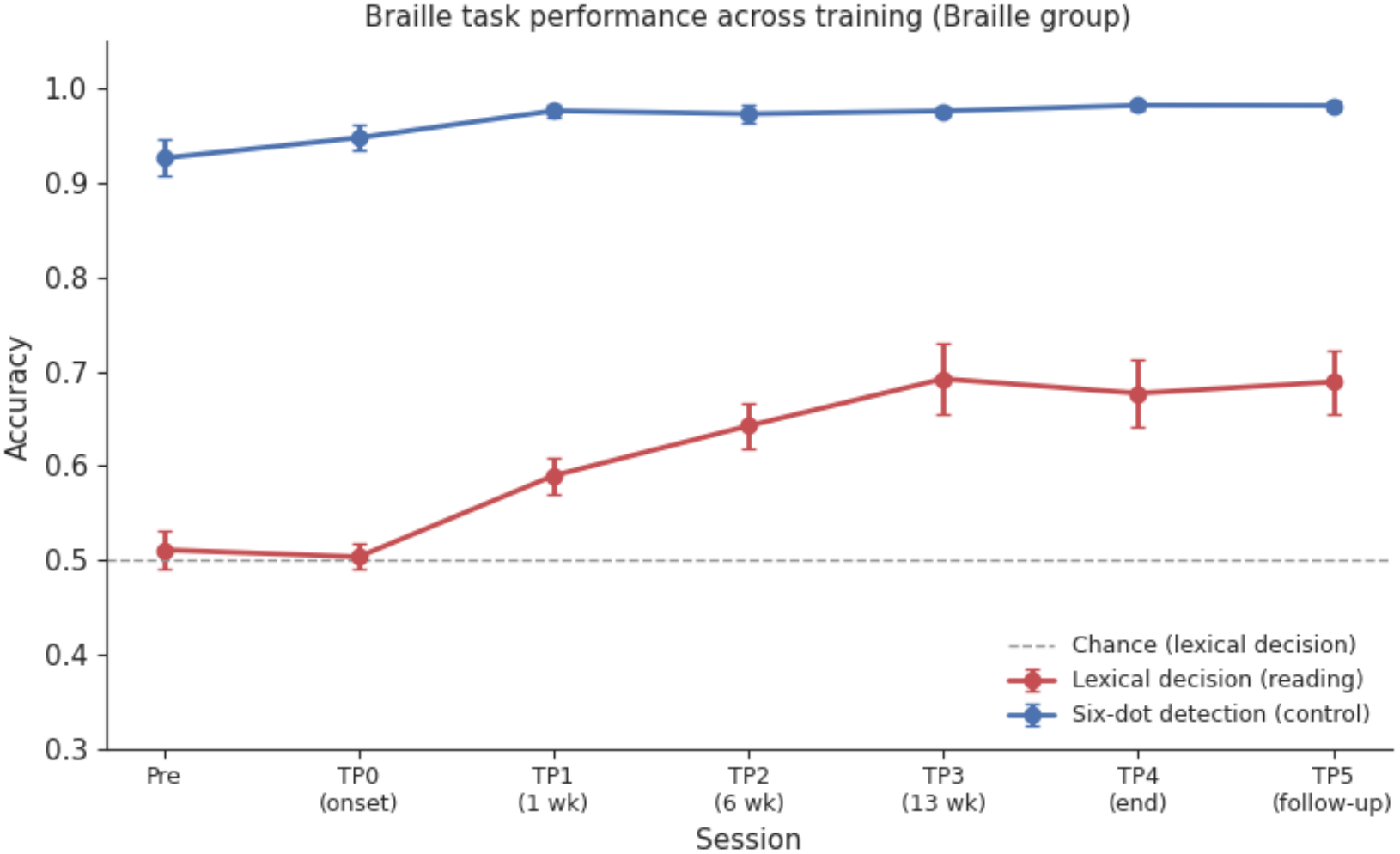
Braille task performance across training (Braille group). Mean accuracy on the lexical decision (reading; red) and six-dot detection (control; blue) conditions of the tactile Braille lexical decision task across sessions (Pre through TP5/follow-up). Error bars denote standard error of the mean; the dashed line marks chance performance (0.50) for the lexical decision condition. Lexical decision accuracy improves from near chance at baseline over the course of training, while six-dot detection remains near ceiling.

**Table 7:** Exploratory regional analysis of longitudinal nodal connectivity change: Braille vs. Music. Regions reaching an uncorrected threshold of *p <* 0.05 are listed, ordered by the magnitude of the group difference (Δ). Positive Δ values indicate a greater longitudinal change in the Braille group; negative values indicate a greater change in the Music group.

| **Region** | **Type** | Δ **(Braille - Music)** | **Uncorrected** *p* | **FDR-corrected** *p* |
|---|---|---|---|---|
| L Somatomotor 16 | Cortical | +7.33 × 10<sup>−4</sup> | 0.001 | 0.319 |
| R Pulvinar (thal.) | Subcort./cereb. | +5.88 × 10<sup>−4</sup> | 0.014 | 0.460 |
| R Default (pCunPCC) 2 | Cortical | +5.20 × 10<sup>−4</sup> | 0.005 | 0.426 |
| R Substantia Nigra pars reticulata | Subcort./cereb. | +5.19 × 10<sup>−4</sup> | 0.006 | 0.426 |
| R Somatomotor 40 | Cortical | +5.17 × 10<sup>−4</sup> | 0.005 | 0.426 |
| L Limbic (TempPole) 5 | Cortical | +4.52 × 10<sup>−4</sup> | 0.017 | 0.460 |
| R Visual 7 | Cortical | −4.24 × 10<sup>−4</sup> | 0.026 | 0.460 |
| Cerebellum (region 8) | Subcort./cereb. | −3.83 × 10<sup>−4</sup> | 0.017 | 0.460 |
| R Globus Pallidus internus | Subcort./cereb. | +3.52 × 10<sup>−4</sup> | 0.001 | 0.319 |
| L Ventral Pallidum | Subcort./cereb. | +3.47 × 10<sup>−4</sup> | 0.017 | 0.460 |
| L Default (pCunPCC) 9 | Cortical | +3.45 × 10<sup>−4</sup> | 0.026 | 0.460 |
| R SNc/PBP/VTA | Subcort./cereb. | +3.42 × 10<sup>−4</sup> | 0.006 | 0.426 |
| L Default (PFC) 9 | Cortical | +3.40 × 10<sup>−4</sup> | 0.037 | 0.543 |
| L Substantia Nigra pars reticulata | Subcort./cereb. | +3.28 × 10<sup>−4</sup> | 0.041 | 0.563 |
| R Visual 29 | Cortical | −3.28 × 10<sup>−4</sup> | 0.013 | 0.460 |
| L DorsAttn (FEF) 4 | Cortical | −3.12 × 10<sup>−4</sup> | 0.020 | 0.460 |
| L Control (Cing) 1 | Cortical | +3.10 × 10<sup>−4</sup> | 0.021 | 0.460 |
| R Control (PFCmp) 2 | Cortical | +3.06 × 10<sup>−4</sup> | 0.024 | 0.460 |
| L Salience/VentAttn (FrOperIns) 9 | Cortical | −3.02 × 10<sup>−4</sup> | 0.036 | 0.543 |
| L DorsAttn (FEF) 3 | Cortical | −2.87 × 10<sup>−4</sup> | 0.046 | 0.594 |
| R DorsAttn (FEF) 1 | Cortical | −2.81 × 10<sup>−4</sup> | 0.007 | 0.456 |
| R Medial Dorsal (thal.) | Subcort./cereb. | +2.81 × 10<sup>−4</sup> | 0.043 | 0.572 |
| R Central Lateral/Post. Lat./Med. Pulvinar | Subcort./cereb. | +2.79 × 10<sup>−4</sup> | 0.026 | 0.460 |
| L Default (PFC) 15 | Cortical | −2.72 × 10<sup>−4</sup> | 0.033 | 0.543 |
| R Default (PFCv) 4 | Cortical | −2.60 × 10<sup>−4</sup> | 0.009 | 0.460 |
| L Somatomotor 17 | Cortical | +2.56 × 10<sup>−4</sup> | 0.027 | 0.460 |
| L DorsAttn (Post) 12 | Cortical | −2.51 × 10<sup>−4</sup> | 0.020 | 0.460 |
| R Somatomotor 21 | Cortical | +2.41 × 10<sup>−4</sup> | 0.021 | 0.460 |
| R DorsAttn (FEF) 2 | Cortical | −2.37 × 10<sup>−4</sup> | 0.015 | 0.460 |
| R Salience/VentAttn (TempOccPar) 7 | Cortical | −2.35 × 10<sup>−4</sup> | 0.023 | 0.460 |
| L Salience/VentAttn (Med) 5 | Cortical | +2.15 × 10<sup>−4</sup> | 0.020 | 0.460 |
| R DorsAttn (Post) 11 | Cortical | −1.99 × 10<sup>−4</sup> | 0.040 | 0.563 |
| R Salience/VentAttn (FrOperIns) 5 | Cortical | −1.88 × 10<sup>−4</sup> | 0.035 | 0.543 |

**Table 8:** Regional analysis of longitudinal nodal betweenness change. For each comparison, ROIs that reached an uncorrected threshold of *p <* 0.05 are shown, with the group difference (Δ), uncorrected permutation *p*, and FDR-corrected *q* across the regional set. Positive Δ indicates greater change in the first-named group. ROIs were defined from prior learning literature (Music: basal ganglia and cerebellum; Braille: somatomotor network). No ROI survived FDR correction. However, the right putamen approached corrected significance in the Music vs. Control comparison (*q* = 0.054).

| **Comparison** | **ROI** | Δ | **Uncorr.** *p* | **FDR** *q* |
|---|---|---|---|---|
| *Music vs. Control* (basal ganglia + cerebellum, 15 ROIs) |  |  |  |  |
|  | R Putamen | +3.20 × 10<sup>−4</sup> | 0.004 | 0.054 |
|  | R Globus Pallidus int. | −2.40 × 10<sup>−4</sup> | 0.010 | 0.072 |
|  | Cerebellum (region 1) | +3.33 × 10<sup>−4</sup> | 0.049 | 0.210 |
| *Braille vs. Control* (somatomotor, 77 ROIs) |  |  |  |  |
|  | R Somatomotor 40 | +6.25 × 10<sup>−4</sup> | 0.001 | 0.077 |
|  | L Somatomotor 16 | +8.21 × 10<sup>−4</sup> | 0.003 | 0.115 |
|  | L Somatomotor 17 | +2.74 × 10<sup>−4</sup> | 0.045 | 0.761 |
|  | L Somatomotor 19 | +2.07 × 10<sup>−4</sup> | 0.047 | 0.761 |
|  | R Somatomotor 23 | −3.00 × 10<sup>−4</sup> | 0.049 | 0.761 |
| *Braille vs. Music* (combined set, 93 ROIs) |  |  |  |  |
|  | L Somatomotor 16 | +7.33 × 10<sup>−4</sup> | 0.001 | 0.127 |
|  | R Globus Pallidus int. | +3.52 × 10<sup>−4</sup> | 0.004 | 0.133 |
|  | R Somatomotor 40 | +5.17 × 10<sup>−4</sup> | 0.004 | 0.133 |
|  | Cerebellum (region 8) | −3.83 × 10<sup>−4</sup> | 0.018 | 0.370 |
|  | L Somatomotor 17 | +2.56 × 10<sup>−4</sup> | 0.023 | 0.370 |
|  | R Somatomotor 21 | +2.41 × 10<sup>−4</sup> | 0.024 | 0.370 |

### 3.5 Exploratory Regional Analyses

In the targeted regional analyses, the right putamen showed the strongest effect, nearing significance after FDR correction (q = 0.054, compared to q *≈* 0.86 in the whole-brain analysis), followed by the right globus pallidus internus (q = 0.072). The right and left somatomotor cortex nodes showed the strongest Braille somatomotor effects, reaching uncorrected significance (p = 0.001 and 0.003) but not surviving correction (Supplementary Figures S6-S8). To complement the nodal analysis, we also summarized reorganization at the system level by averaging betweenness change across all nodes within each system, yielding a single value per participant per system. No system differed significantly between the groups (Supplementary Table S1). In particular, the basal ganglia showed no system-level effect as the constituent node effects were bidirectional; the putamen increased while the pallidum decreased, and thus canceled when averaged. The regional analysis was also repeated under the independent pipeline using the Schaefer 156 and Schaefer 256 parcellations (Supplementary Tables S2-S5; Supplementary Figures S9-S14). No ROI survived FDR correction in either parcellation, but the right globus pallidus internus was the most robust basal-ganglia node in the Music vs. Control comparison (*q* = 0.096 and 0.163, respectively).

### 3.6 Exploratory Brain-Behavior Correlations in Braille Training

Behavioral performance in the Braille group (n = 16) for the tactile Braille lexical decision task (LDT-TactBra) and a six-dot detection control condition showed lexical decision accuracy began near chance (*∼*0.50) at baseline and improved over the course of training, while six-dot detection accuracy remained near perfect accuracy throughout.

Two regions showed nominal, positive associations with lexical decision improvement: the left somatomotor cortex (LH SomMot 16; *ρ* = 0.50, *p* = 0.048) and the right globus pallidus internus (RH-GPi; *ρ* = 0.63, *p* = 0.009). In both cases, the relationship was specific to the reading condition: neither region showed a comparable positive association with the six-dot detection control (LH SomMot 16, *ρ* = −0.34; RH-GPi, *ρ* = −0.56). The associations are shown in Figure 13 and Figure S15. No correlations survived FDR correction.

**Figure 13:**
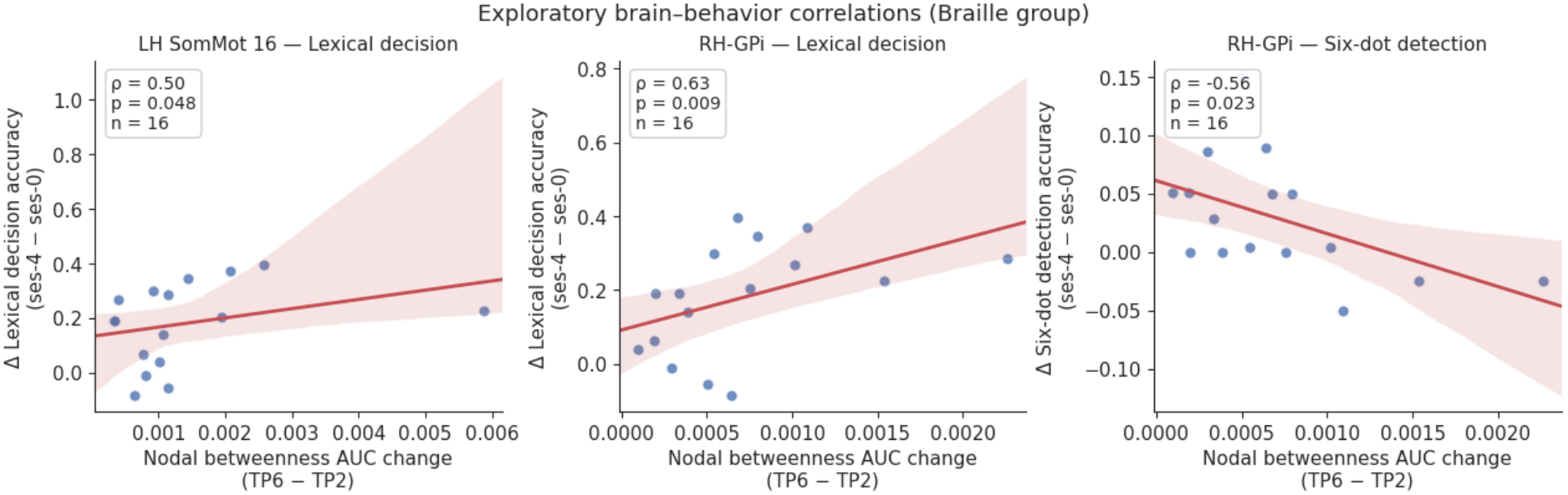
Exploratory brain–behavior correlations in the Braille group (n = 16). Each panel plots the longitudinal change in nodal betweenness (AUC across network densities, TP6 - TP2) against the corresponding change in behavioral accuracy (ses-4 - ses-0). Left: left somatomotor cortex (LH SomMot 16) versus lexical decision improvement. Center: right globus pallidus internus (RH-GPi) versus lexical decision improvement. Right: RH-GPi versus six-dot detection (control) change. Red lines show the least-squares fit and shaded bands the 95% confidence interval; Spearman ρ, uncorrected *p*, and *n* are inset. The positive associations with lexical decision are not mirrored in the six-dot control condition.

## Discussion

This study applied graph theoretical analysis to the LEARNING BRAIN dataset to examine whether cross-modal Braille training and sensorimotor piano training induce distinct patterns of whole-brain functional network reorganization. Findings from the primary linear mixed model on global metrics found that neither form of learning produced significant longitudinal changes in global graph metrics - a null result that was consistent across parcellations. In the secondary network topological change analysis, intensive piano training in the Music group differed from the Control group with lower normalized clustering and small-worldness and longer characteristic and normalized path length. Comparatively, Braille training did not differ from Control at the global level on any global measure. The Music and Braille groups differed in path length. While the overall findings did not match our initial hypothesis with regard to integration and segregation across learning types, these results tentatively suggest that piano training may be accompanied by more distributed whole-brain connectivity changes, while Braille reorganization appears more confined to specific regions and did not alter global topology over the longitudinal timescale studied. At the regional level, no nodes survived correction, but several nominal nodes consistently emerged across different comparisons and analyses within the basal ganglia and cerebellar nodes for piano training and somatomotor nodes for Braille.

### 4.1 Piano training may reduce local segregation

In the network topological change analysis, the absolute-change networks of the Music group showed significantly lower normalized clustering and small-worldness across all densities tested, relative to the Control group. Additionally, we observed longer characteristic and normalized path length that reached significance for the Music group at lower densities. Normalized clustering defines local segregation relative to a matched random network, and small-worldness summarizes the balance between segregation and integration (Rubinov & Sporns 2010; Humphries & Gurney 2008). The reduction in both of these metrics is consistent with a shift towards a more diffusely distributed and less locally clustered network organization following piano training. The longer characteristic and normalized path length indicate that these distributed changes were not accompanied by shorter global communication paths. Notably, the raw clustering coefficient and modularity did not differ, showing that the effect appeared only in normalized network measures and not in the raw connectivity measures.

While the findings did not support a model of increased segregation with longitudinal piano training per se, our observation of reduced normalized clustering and small-worldness is compatible with the idea that intensive bimanual piano learning engages a distributed pattern of change across sensorimotor, cerebellar, and attentional systems resulting in a broadly interconnected network (Herholz & Zatorre 2012). The results and observed regional effects are also consistent with prior analyses of this dataset, which reported strengthened sensorimotor-network connectivity in piano learners (Herman et al. 2023) and training-related changes in the cortico-cerebellar motor network and auditory-motor integration areas (Olszewska et al. 2024a; Olszewska et al. 2025).

The direction of this reorganization should be interpreted in the context that network integration and segregation are dynamic and timescale-dependent (Finc et al. 2026). While some prior work associates skill learning with increased segregation and modularity (Cohen & D’Esposito 2016; Park et al. 2023), short-term task automatization has also been associated with large-scale reconfiguration involving both integrative and segregative processes, such as the release of fronto-parietal control and shifts in attention-network coupling (Mohr et al. 2016). In our data, the dorsal attention network emerged as a nominal feature in the Music group relative to the Braille group, which may reflect the attention-demanding phase of learning captured by the relatively short 6 month training window, although these effects did not survive correction. It remains possible that this framework may have captured early-stage reorganization that would produce more specialized organization with extended practice, which could not be assessed within the current study design’s time frame.

### 4.2 Braille training may not alter global topology

The Braille group did not differ from the Control group on any global metric, and thus, our initial hypothesis that Braille training would increase network integration was not supported. One explanation may be that cross-modal Braille plasticity is concentrated in a small number of specific regions, such as the coupling between visual word-form regions and somatosensory cortex (Siuda-Krzywicka et al. 2016; Gaca et al. 2025; Matuszewski et al. 2021; Molendowska et al. 2021). As global graph metrics summarize connectivity across the whole brain, they are relatively insensitive to changes that affect only a few regions. Consistent with this result, the edge-level difference matrices did not show a concentrated cluster of reorganization strong enough to shift global topology.

### 4.3 Music and Braille training diverge from each other

In the network topological change analysis, we observed that the Music and Braille training groups differed significantly in characteristic and normalized path length, with the Music group showing slightly longer paths than the Braille group. A shorter path length reflects more efficient, integrated communication across the network (Rubinov & Sporns 2010). Thus, the longer paths identified in the Music group are consistent with reorganization that was distributed across the network rather than consolidated. This divergence indicates that the two forms of learning engage the brain in distinct ways at the whole-brain level: within-modality sensorimotor piano training may reorganize communication broadly (Bassett et al. 2015; Taubert et al. 2011), whereas cross-modal Braille learning was limited to more localized visual-somatosensory reorganization that did not alter global architecture to a detectable extent (Siuda-Krzywicka et al. 2016; Gaca et al. 2025).

Although no nodal betweenness differences survived FDR correction, exploratory analysis identified nominal nodes that reached an uncorrected threshold that were distributed across various systems. In both Music comparisons, they were most frequently represented in subcortical and cerebellar regions, including the putamen, pallidum, and cerebellum, while the Braille comparison was characterized by somatomotor nodes. The subcortical and cerebellar involvement in the Music group is consistent with the well-established cortico-basal ganglia-cerebellar circuit implicated in motor sequence learning and the development of automaticity (Doyon & Benali 2005; Ashby et al. 2010; Tzvi et al. 2015; Chen et al. 2026). The somatomotor involvement in the Braille group aligns with the gradual somatosensory reorganization observed in sighted tactile-reading learners (Matuszewski et al. 2021; Molendowska et al. 2021). The larger somatomotor ROI set in the Braille comparison (77 nodes) likely reduced the sensitivity of FDR correction relative to the smaller Music ROI set, which may partly explain why no Braille node survived correction despite strong uncorrected effects. The attention-related nodes identified, including dorsal attention (frontal eye fields) and salience/ventral attention regions, were also represented in the nominal effects. This result is consistent with literature linking early skill acquisition and automatization to shifts in attention-network coupling and a release of fronto-parietal control (Mohr et al. 2016).

Among the nominal regions, we identified the right globus pallidus internus (GPi), which consistently came up across different analyses. In the primary Schaefer 456 analysis, the right GPi emerged as a nominal node in both the Music vs. Control (*p* = 0.007) and Braille vs. Music (*p* = 0.001) comparisons, and it remained the most robust basal-ganglia node across coarser parcellations we tested (Supplementary Tables S3, S5). Its longitudinal betweenness change also correlated with Braille reading gains in the exploratory brain–behavior analysis. The GPi serves as the principal output nucleus of the basal ganglia and is central to the cortico-basal-ganglia loops implicated in the consolidation and automatization of practiced movements (Doyon & Benali 2005; Ashby et al. 2010). The GPi emerged in both the Music vs. Control and Braille vs. Music comparisons, which is consistent with reorganization of basal-ganglia output during skill learning rather than a modality-specific effect. Although no GPi effect survived FDR correction, the fact that it surfaced across three parcellations and has a behavioral link made it stand out as a promising region-specific finding for further confirmatory testing.

### 4.4 Utility of graph theory in understanding of whole-brain topology

A major strength of the graph theoretical approach is that it characterizes the brain’s relational architecture: how regions are positioned within the whole-brain communication structure, rather than relying on the magnitude of regional activation or connectivity of a predefined seed or network, thus complementing prior seed- and task-based analyses with a novel whole-brain layer of findings related to skill training.

Indeed, our results are convergent with prior analyses and whole-brain frameworks. Herman et al. (2023) reported strengthened connectivity within the sensorimotor network in musicians, and task-based analyses of the same dataset demonstrated piano training-related reorganization across sensorimotor cortex, cerebellum, and parietal regions, with less reliance on attention and control areas as movements become more automatic (Olszewska et al. 2024a; Olszewska et al. 2025; Mohr et al. 2016; Ashby et al. 2010). Our results add a resting-state, whole-brain layer to this understanding of activation changing in specific regions, indicating that piano training of approximately six months was associated with reduced local segregation and more distributed network reorganization in terms of network topological change.

More broadly, our findings are consistent with the conceptual framework that the brain reorganizes in a manner that reflects the specific demands of the skill being learned. Intensive sensorimotor learning involved in piano, which coordinates motor, auditory, and somatosensory systems, was accompanied by reduced local segregation and more distributed reorganization in the secondary analysis. In contrast, cross-modal Braille learning was not associated with significant global change, but instead appears to be confined to a more limited set of connections.

### 4.5 Brain-behavior relationships in Braille learning

A key question is whether participants who displayed greater neural reorganization also improved more in the skill learned. Establishing this brain-behavior link allows us to align longitudinal changes with the acquisition of the skill itself (DeSouza et al. 2012). Our exploratory analysis provides preliminary evidence that the longitudinal connectivity changes we observed in preceding analyses may be behaviorally meaningful and strengthen the interpretation of graph metrics as candidate markers of learning-related plasticity.

Within the Braille group, greater nodal betweenness change in the left somatomotor cortex and right globus pallidus internus was nominally associated with larger gains in Braille reading accuracy. This positive association was present for the lexical decision (reading) condition but not the six-dot detection control (for which the RH-GPi association was instead negative and nominally significant), indicating that the positive brain–behavior coupling was specific to Braille reading rather than general tactile detection (Figure 13; Figure S15). The somatomotor association is consistent with the gradual somatosensory reorganization reported in sighted tactile-reading learners (Matuszewski et al. 2021; Molendowska et al. 2021), while the pallidal association aligns with the role of cortico-basal ganglia circuits in skill acquisition and automatization (Doyon & Benali 2005; Ashby et al. 2010). The strongest behavioral association involved a left somatomotor parcel (LH SomMot 16), contralateral to the right reading hand, while the right somatomotor cortex (RH SomMot 40) showed the largest effect in the regional analysis. Bilateral somatomotor engagement is consistent with large-scale cortical reorganization in sighted Braille readers (Siuda-Krzywicka et al. 2016), while the left-lateralized locus of the behavioral correlation aligns with the contralateral representation of the reading hand.

These associations did not survive FDR correction and should therefore be regarded as exploratory, particularly given the small sample (n = 16), which limits the stability and power of correlation estimates. We additionally note that brain and behavioral measures were drawn from separate scans acquired at matched time points (resting-state connectivity and the LDT task, respectively). A comparable analysis in the Music group was not feasible due to the absence of baseline playback data (at ses-0), the increasing difficulty of pieces across sessions, and near-perfect performance on the one commonly played piece.

### 4.6 Limitations

There are several limitations to this analysis. First, the final sample size was relatively small, limiting the statistical power of analyses. The linear mixed model included 57 participants (Braille n=16, Music n=24, Control n=17), while the network topological change and regional analyses, which required usable data at both time points, were restricted to 54 participants (Braille n=16, Music n=23, Control n=15). Additionally, no nodal betweenness effects survived FDR correction in the three comparisons, suggesting the sample size was too small to isolate training effects to specific hubs. Second, graph metric values depend on the analytical choices we have made, such as the parcellation atlas (Schaefer 456), density threshold ranges, and the handling of in-scanner motion in the fMRI data. Although we mitigated this through using threshold-independent AUC summaries and non-parametric permutation testing, our results may not generalize across all pipeline choices (for instance, with a different atlas, density range, or methodology). Third, global summary metrics average across the entire brain, and thus changes confined to a few specific regions could remain undetected through our analysis approach. Fourth, we solely analyzed two time points (baseline and end of training), and the intermediate time points and post-training follow-up were not studied. Finally, the brain-behavior analysis was exploratory and restricted to the Braille group. The associations we identified require confirmation in larger, balanced samples.

## Conclusion

Applying a graph theory framework to the LEARNING BRAIN dataset, we modeled longitudinal change in whole-brain functional network organization from baseline to the end of training across three skill learning conditions (Olszewska et al. 2026a). In our primary linear mixed model analysis neither form of training resulted in significant group *×* time interaction differences in global network metrics. In a secondary network topological change analysis, we found that intensive piano training was associated with reduced local segregation and more diffusely distributed reorganization in whole-brain functional topology, differentiating it from the untrained Control and Braille groups. Braille training did not produce statistically significant topological changes at the global level. At the regional level, no nodes survived correction, though nominal effects consistently appeared in basal-ganglia and cerebellar regions for piano training and somatomotor regions for Braille. The targeted ROI analyses reinforced these whole-brain nodal findings. Together, these findings support the view that different skill-learning modalities reshape functional brain architecture to different spatial extents, but require confirmation in larger samples. Importantly, the graph theoretical framework we employed allowed us to examine the overall organization and topology of the whole-brain network, capturing distributed patterns of change beyond increases and decreases in connectivity between specific ROI pairs.

More broadly, understanding the ways different types of training reshape neural architecture can inform targeted educational interventions and rehabilitation strategies such as for individuals with motor or sensory impairments or neurological disorders, where there are limited objective markers of recovery. If reduced network segregation accompanies early skill learning, as we observed in piano training in the secondary analysis, then resting-state graph metrics have the potential to serve as a non-invasive characterization of the effectiveness of rehabilitative training in populations with limited ability to participate in task-based imaging. Furthermore, if validated, these measures may help distinguish broader distributed network changes from circuit-specific patterns of reorganization during training, providing a potential future therapeutic target in training-related rehabilitation (Zhang et al. 2025).

Future work should focus on recruiting larger samples to improve the power of regional and between-group effects, and complement global metrics with targeted network-level analyses and task-based analyses. Incorporating greater density of data (e.g. intermediate time points and follow-up scans) may allow further assessment of whether training-induced plasticity changes persist after training concludes.

