## Supplemental Material for "Dynamic Neural Plasticity and Brain Network Reorganization in Music and Braille Training Using Graph Theoretical Analysis"

### Supplementary Material

#### Supplemental File 1: rs-fMRI Data Quality Control

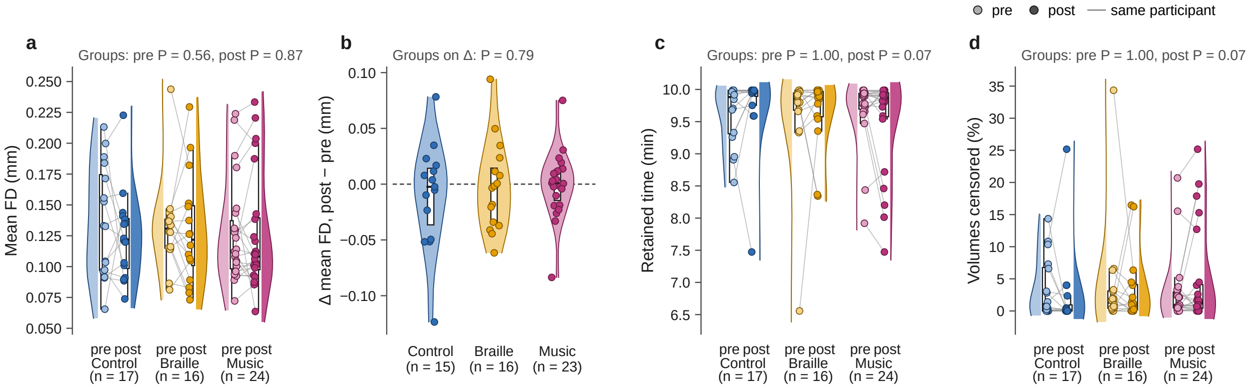


**Figure S1: Head motion in the analyzed sample.** (a) Mean framewise displacement (FD, before censoring) by group and session. (b) Change in mean FD from pre to post in participants with both sessions. (c) Retained scan time after censoring at $FD > 0.3$ mm. (d) Percentage of censored volumes. Grey lines join the runs of a participant; $n$ is the number of participants with at least one included run. $P$ values are Kruskal-Wallis tests between groups.

### Supplemental File 2: Linear Mixed-Model Analysis (No Covariates)

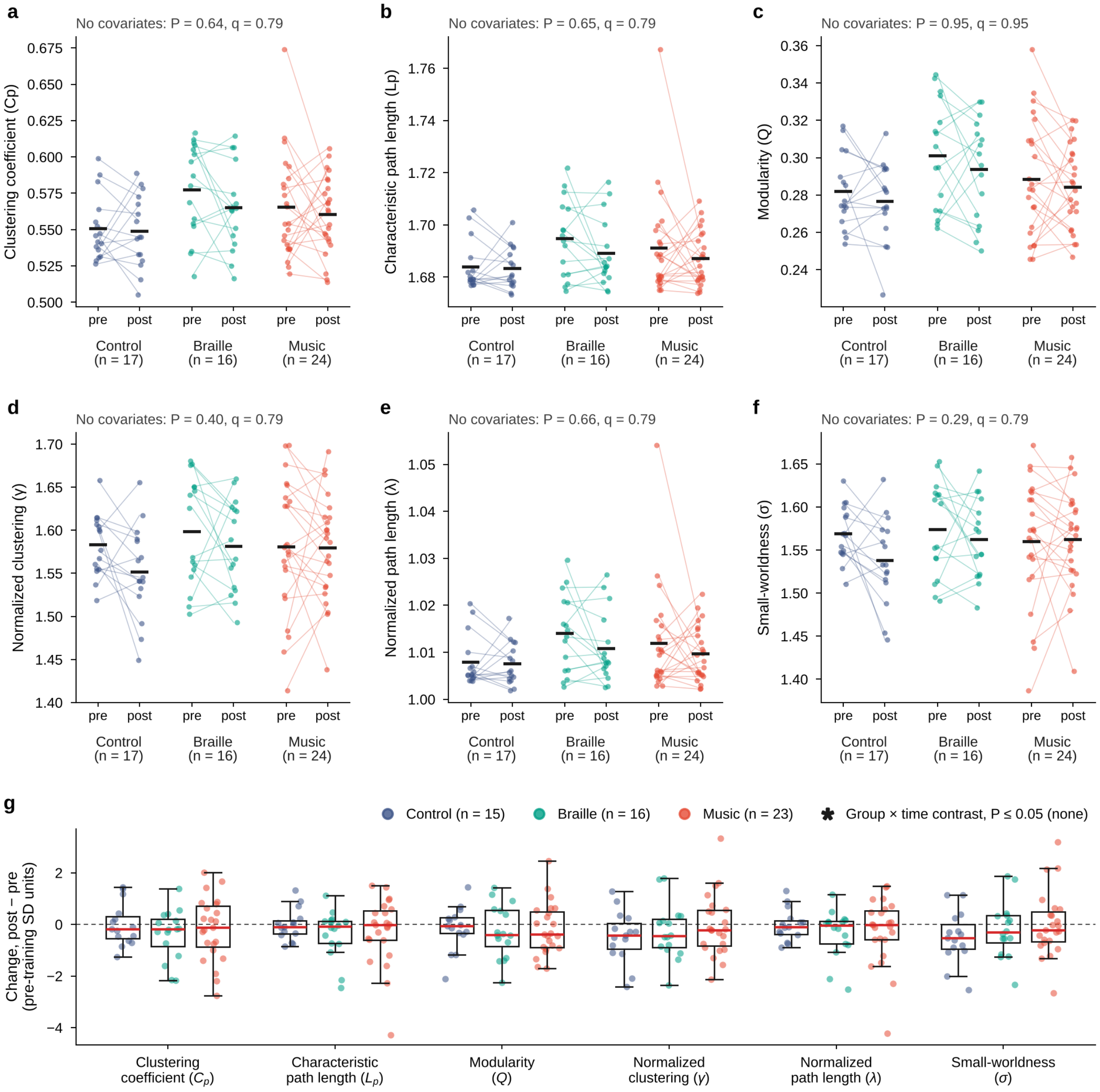



**Figure S2: Global graph measures before and after training, without covariates.** Linear mixed model fitted without age or framewise displacement as covariates of no interest. (a)-(f) Clustering coefficient, characteristic path length, modularity, normalized clustering, normalized path length, and small-worldness (area under the density curve from 0.21 to 0.45, divided by the range) for each run, by group and session. Points represent individual runs, thin lines join the two sessions of a participant, and black bars display group means. $P$ values are likelihood-ratio tests of the group $\times$ time interaction in a linear mixed model with a random intercept per participant (no covariates); $q$ values are Benjamini-Hochberg corrected across the six measures. (g) Pre-to-post change for each participant with both sessions (Control n=15, Braille n=16, Music n=23), divided by the SD of the measure across all pre-training runs. Brackets mark pairwise group $\times$ time contrasts of the mixed model at $P \leq 0.05$.

### Supplemental File 3: Linear Mixed-Model Analysis (Schaefer 156)

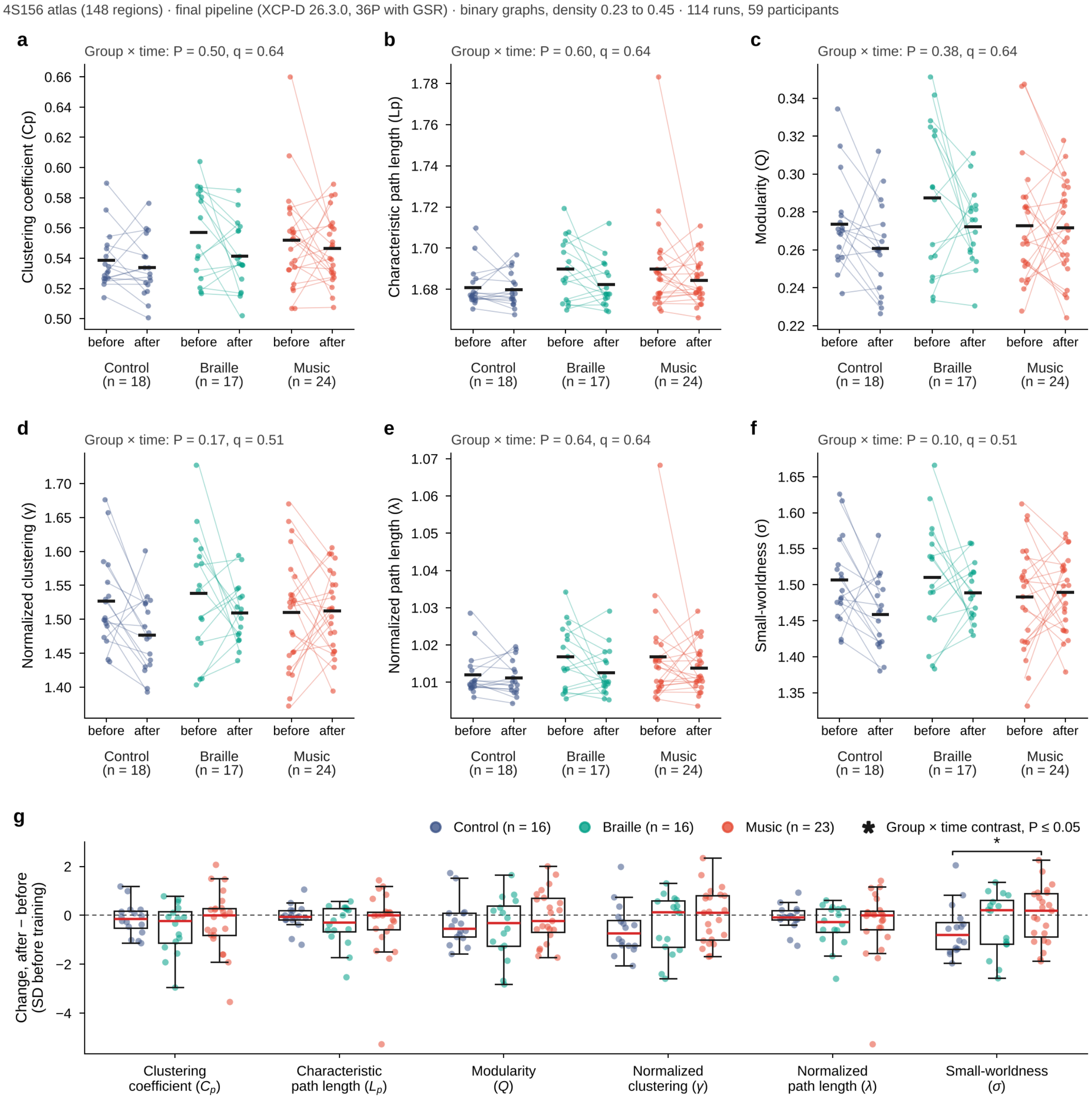


**Figure S3: Global graph measures before and after training (Schaefer 156 atlas, sensitivity pipeline).** Sensitivity analysis under the independent post-processing pipeline (XCP-D 26.3.0, 36P with global signal regression, no spatial smoothing, respiratory-notch motion filtering) using binary graphs over densities 0.23 to 0.45 and the Schaefer 156 (148-region) parcellation; 114 runs, 59 participants. (a)-(f) Clustering coefficient, characteristic path length, modularity, normalized clustering, normalized path length and small-worldness for each run, by group and session. Points represent individual runs, thin lines join the two sessions of participants, and black bars display group means. $P$-values are likelihood-ratio tests of the group $\times$ time interaction in a linear mixed model with age and between- and within-participant mean framewise displacement as covariates and a random intercept per participant; $q$-values are Benjamini-Hochberg corrected across the six measures. (g) Pre-to-post change of each participant with both sessions (Control n=16, Braille n=16, Music n=23), divided by the SD of the measure across all pre-training runs. Brackets mark pairwise group $\times$ time contrasts of the mixed model with $P \leq 0.05$. No group $\times$ time interaction survived correction.

### Supplemental File 4: Linear Mixed-Model Analysis (Schaefer 256)

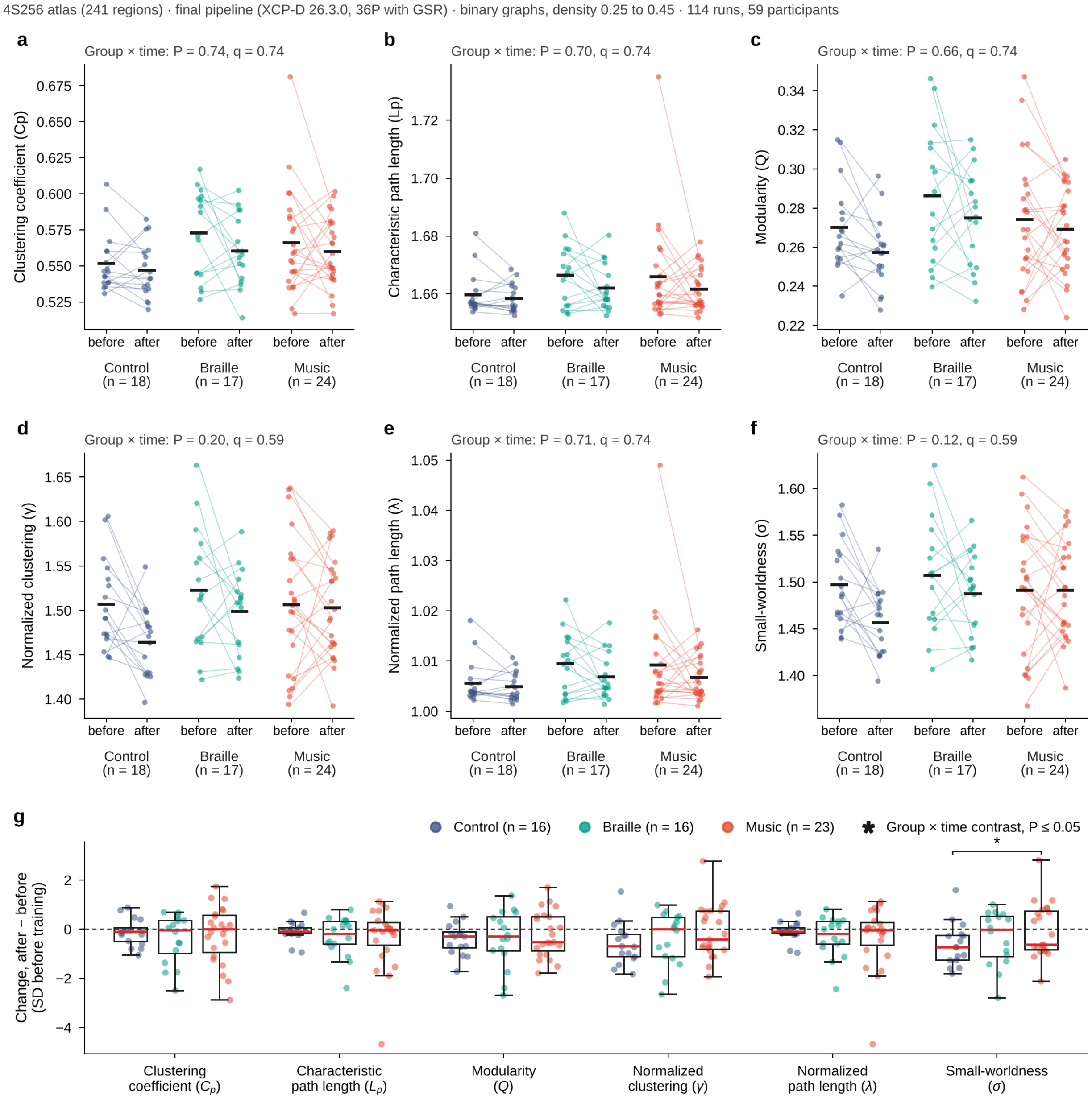


**Figure S4: Global graph measures before and after training (Schaefer 256 atlas, sensitivity pipeline).** Sensitivity analysis under the independent post-processing pipeline (XCP-D 26.3.0, 36P with global signal regression, no spatial smoothing, respiratory-notch motion filtering) using binary graphs over densities 0.23 to 0.45 and the Schaefer 256 parcellation; 114 runs, 59 participants. Metrics and conventions as in Figure S3. No group $\times$ time interaction survived correction.

### Supplemental File 5: Linear Mixed-Model Analysis (Gordon)

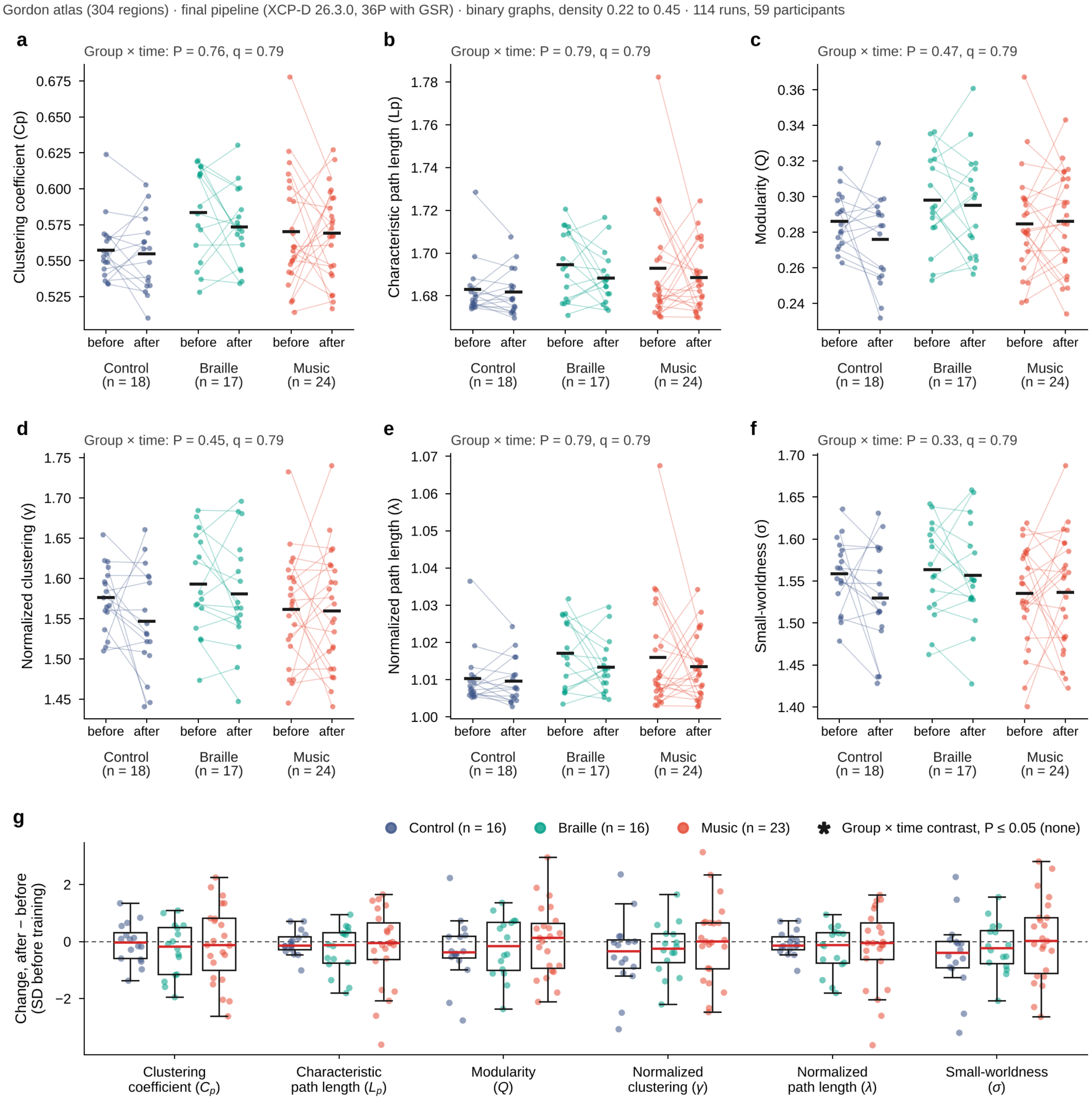



**Figure S5: Global graph measures before and after training (Gordon 333 atlas, sensitivity pipeline).** Sensitivity analysis under the independent post-processing pipeline (XCP-D 26.3.0, 36P with global signal regression, no spatial smoothing, respiratory-notch motion filtering) using binary graphs over densities 0.23 to 0.45 and the Gordon (333-parcel) cortical parcellation; 114 runs, 59 participants. Metrics and conventions as in Figure S3. No group $\times$ time interaction survived correction.

### Supplemental File 6: Exploratory Regional Analyses (Schaefer 456)

| Comparison | System | $n$ nodes | $\Delta$ | Welch $t$ | perm $p$ | FDR $q$ |
|---|---|---|---|---|---|---|
| Music vs. Control | Basal ganglia | 6 | $+9.2 \times 10^{-5}$ | 1.52 | 0.142 | 0.239 |
| Music vs. Control | Cerebellum | 9 | $+1.0 \times 10^{-4}$ | 1.33 | 0.239 | 0.239 |
| Braille vs. Control | Somatomotor | 77 | $+1.4 \times 10^{-5}$ | 0.39 | 0.703 | 0.703 |
| Braille vs. Music | Basal ganglia | 6 | $+1.7 \times 10^{-5}$ | 0.24 | 0.803 | 0.803 |
| Braille vs. Music | Cerebellum | 8 | $-1.4 \times 10^{-4}$ | $-1.85$ | 0.126 | 0.379 |
| Braille vs. Music | Somatomotor | 77 | $+1.6 \times 10^{-5}$ | 0.45 | 0.677 | 0.803 |

**Table S1: Network-level summary of exploratory regional analyses (Schaefer 456).** For each regional system, nodal betweenness change (AUC, TP6 - TP2) was averaged across all constituent nodes to produce one value per participant, which was then compared between groups with permutation tests. $\Delta$ is the group difference (first-named group minus second). $q$ values are Benjamini-Hochberg corrected within each comparison. No system differed significantly between groups. Node counts per system may differ across comparisons as consensus ROI masking retains only parcels with valid data across subjects in a given comparison.

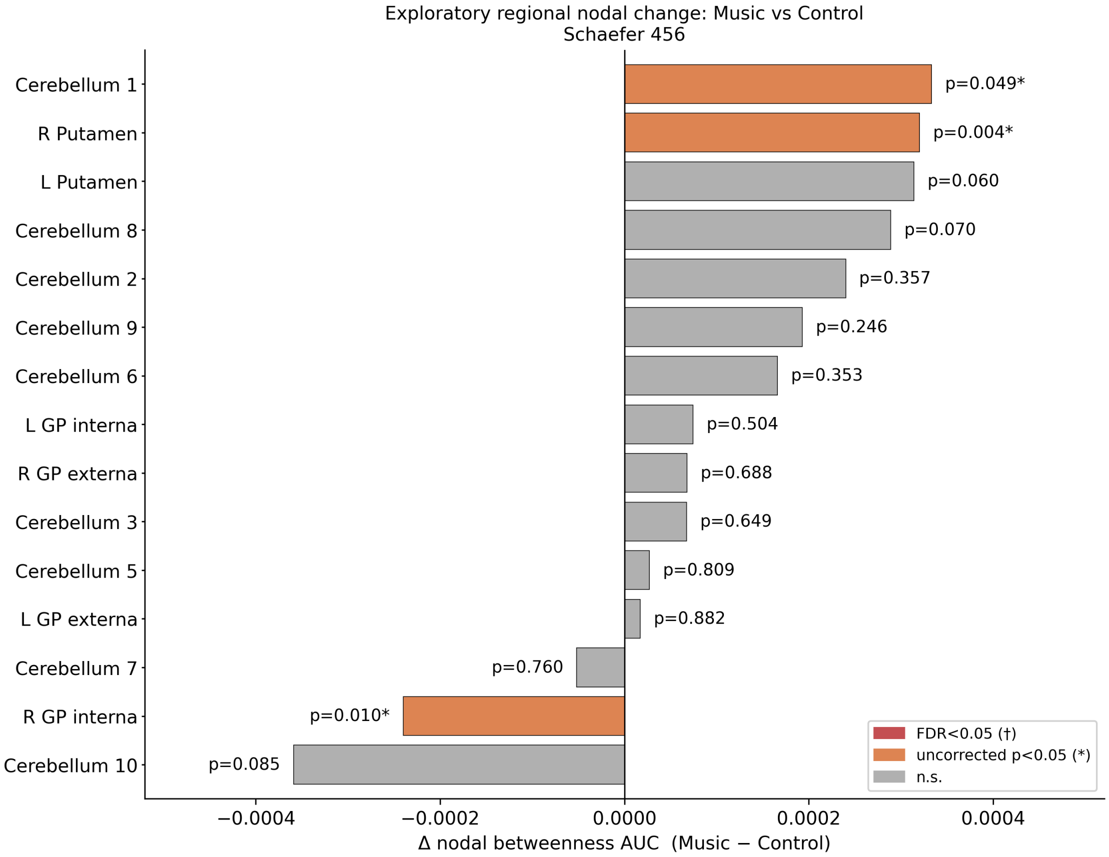



**Figure S6: Exploratory regional nodal betweenness change: Music vs. Control (Schaefer 456).** Group difference in nodal betweenness change (AUC, TP6 - TP2) for each regional Music ROI (basal ganglia and cerebellum), ordered by effect. Bars are colored by significance (orange: uncorrected $p < 0.05$; grey: non-significant). Values alongside bars show the uncorrected permutation $p$. Notably, the right putamen and right globus pallidus internus show the strongest effects (no ROI survived FDR correction).

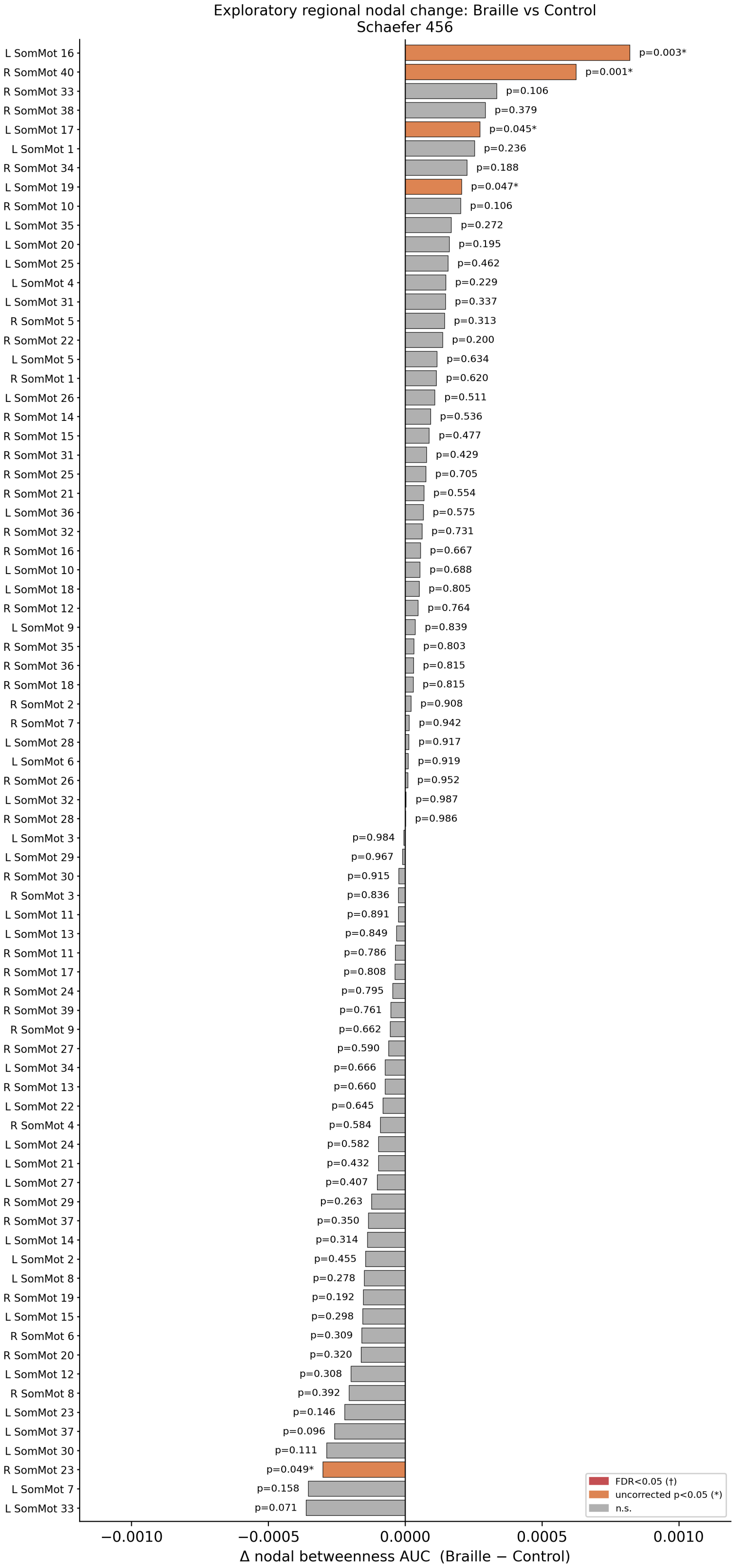


**Figure S7: Exploratory regional nodal betweenness change: Braille vs. Control (Schaefer 456).** Group difference in nodal betweenness change for somatomotor ROIs, ordered by effect. Conventions as in Figure S6. The strongest effects localize to right and left somatomotor cortex (no ROI survived FDR correction).

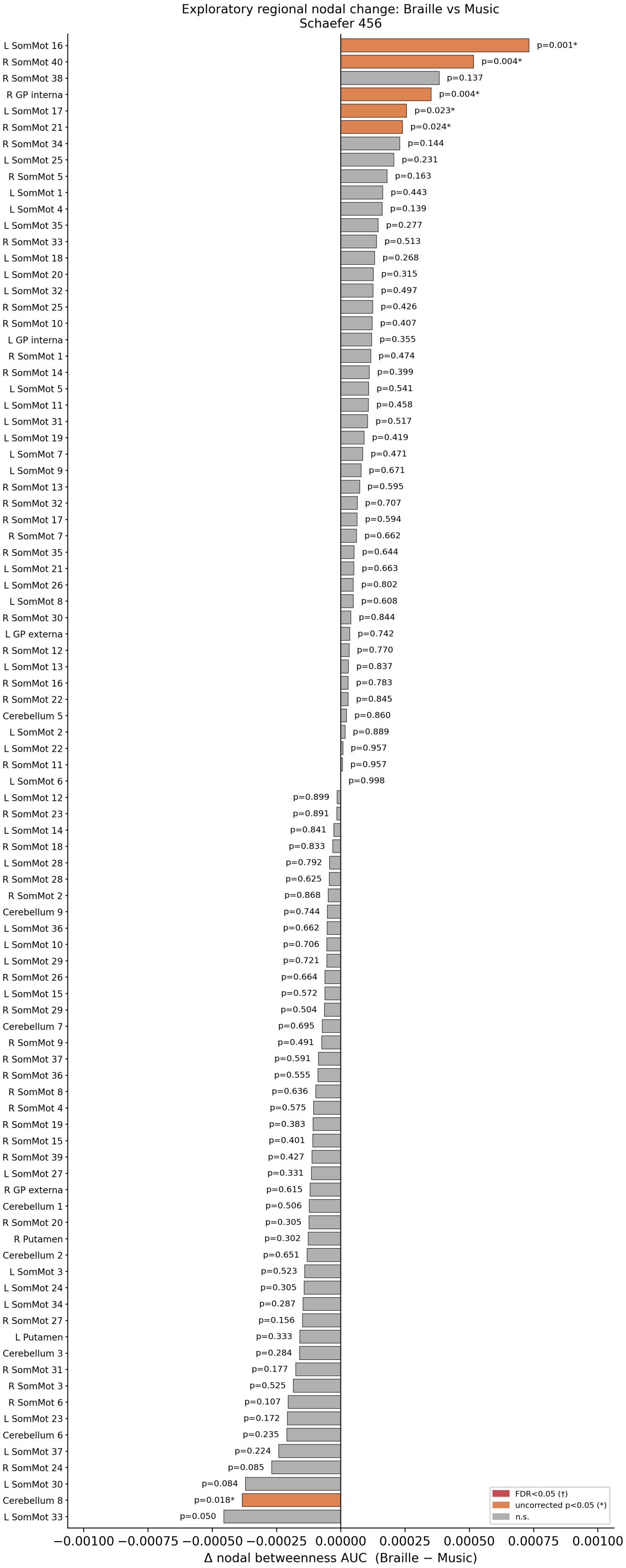


**Figure S8: Exploratory regional nodal betweenness change: Braille vs. Music (Schaefer 456).** Group difference in nodal betweenness change for Music and Braille ROIs, ordered by effect. Conventions as in Figure S6. Nominal effects appear in both the somatomotor cortex and basal ganglia (right globus pallidus internus), consistent with the two skills engaging distinct circuits.

### Supplemental File 7: Exploratory Regional Analyses (Schaefer 156)

| Comparison | System | $n$ nodes | $\Delta$ | Welch $t$ | perm $p$ | FDR $q$ |
|---|---|---|---|---|---|---|
| Music vs. Control | Basal ganglia | 6 | $+5.8 \times 10^{-5}$ | 0.35 | 0.741 | 0.741 |
| Music vs. Control | Cerebellum | 10 | $+2.2 \times 10^{-4}$ | 0.72 | 0.528 | 0.741 |
| Braille vs. Control | Somatomotor | 14 | $-1.8 \times 10^{-4}$ | $-1.07$ | 0.295 | 0.295 |
| Braille vs. Music | Basal ganglia | 6 | $+1.8 \times 10^{-4}$ | 0.73 | 0.435 | 0.633 |
| Braille vs. Music | Cerebellum | 10 | $-4.5 \times 10^{-4}$ | $-1.36$ | 0.215 | 0.633 |
| Braille vs. Music | Somatomotor | 14 | $-8.6 \times 10^{-5}$ | $-0.53$ | 0.633 | 0.633 |

**Table S2: Network-level summary of exploratory regional analyses.** For each regional system, nodal betweenness change (AUC, TP6 - TP2) was averaged across all constituent nodes to produce one value per participant, which was then compared between groups with permutation tests. $\Delta$ is the group difference (first-named group minus second). $q$ values are Benjamini-Hochberg corrected within each comparison. No system differed significantly between groups.

| Comparison | ROI | $\Delta$ | Uncorr. $p$ | FDR $q$ |
|---|---|---|---|---|
| *Music vs. Control* (basal ganglia + cerebellum, 16 ROIs) | | | | |
| | R Globus Pallidus int. | $-9.58 \times 10^{-4}$ | 0.006 | 0.096 |
| | R Putamen | $+5.50 \times 10^{-4}$ | 0.025 | 0.197 |
| *Braille vs. Control* (somatomotor, 14 ROIs) | | | | |
| | *(no ROI reached uncorrected $p < 0.05$)* | | | |
| *Braille vs. Music* (combined set, 30 ROIs) | | | | |
| | R Globus Pallidus int. | $+8.67 \times 10^{-4}$ | 0.008 | 0.234 |

**Table S3: Exploratory regional analysis of longitudinal nodal betweenness change (Schaefer 156).** For each comparison, ROIs that reached an uncorrected threshold of $p < 0.05$ are shown, with the group difference ($\Delta$), uncorrected permutation $p$, and FDR-corrected $q$ across the regional set. Positive $\Delta$ indicates greater change in the first-named group. ROIs were defined from prior learning literature (Music: basal ganglia and cerebellum; Braille: somatomotor network). No ROI survived FDR correction. In Music vs. Control, the right globus pallidus internus was the most robust effect ($q = 0.096$).

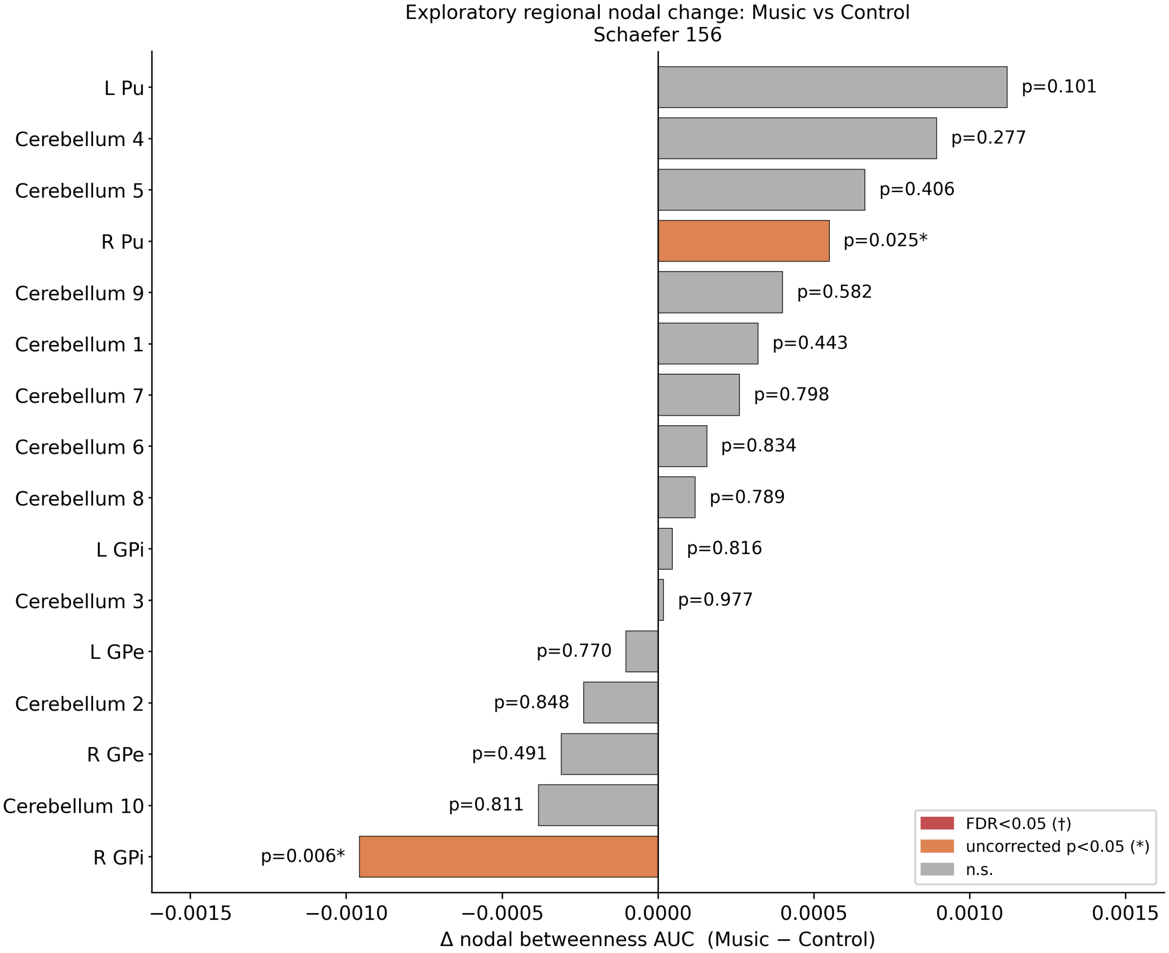


**Figure S9: Exploratory regional nodal betweenness change: Music vs. Control (Schaefer 156).** Group difference in nodal betweenness change (AUC, TP6 - TP2) for each regional Music ROI (basal ganglia and cerebellum), ordered by effect. The colors of the bars represent significance (orange: uncorrected $p < 0.05$; grey: non-significant). The values shown next to the bars are uncorrected permutation $p$. The right globus pallidus internus ($p = 0.006$) and right putamen ($p = 0.025$) show the strongest effects (no ROI survived FDR correction).

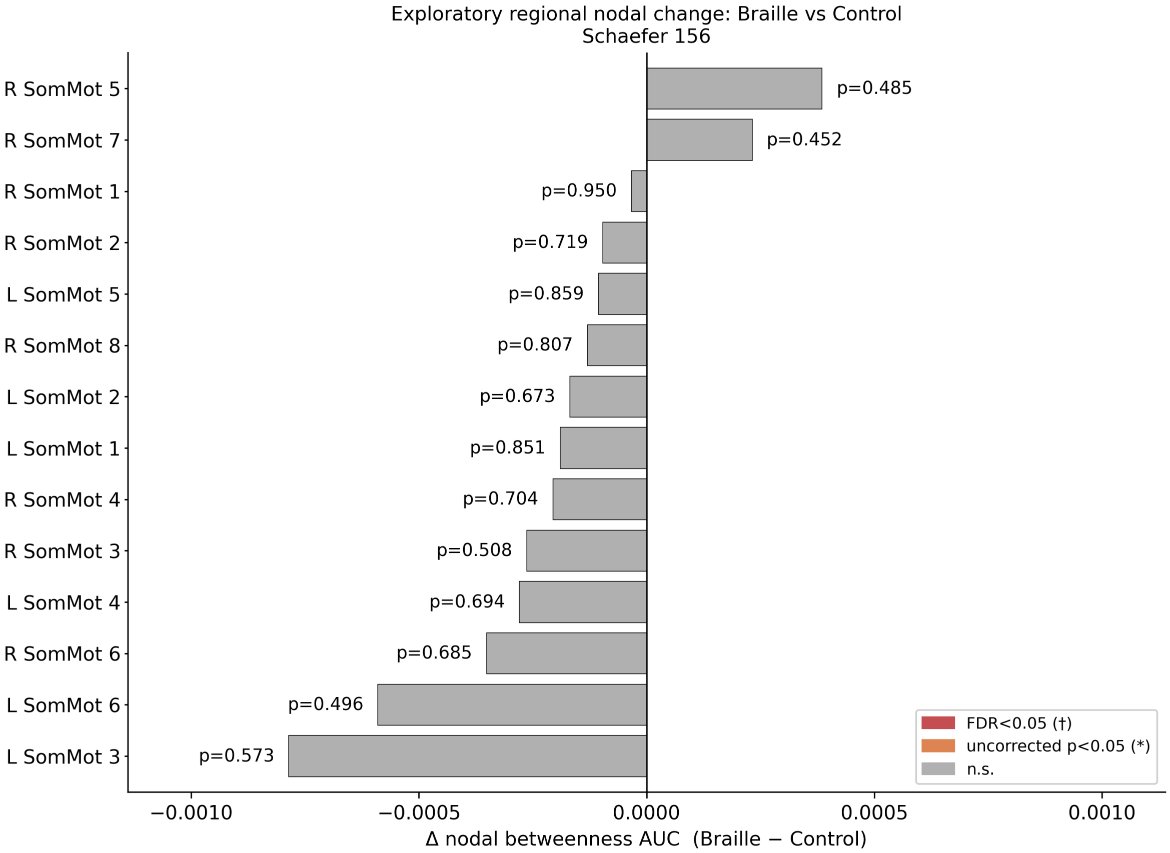


**Figure S10: Exploratory regional nodal betweenness change: Braille vs. Control (Schaefer 156).** Group difference in nodal betweenness change for somatomotor ROIs, ordered by effect. Conventions as in Figure S9. No ROI reached uncorrected $p < 0.05$, and none survived FDR correction.

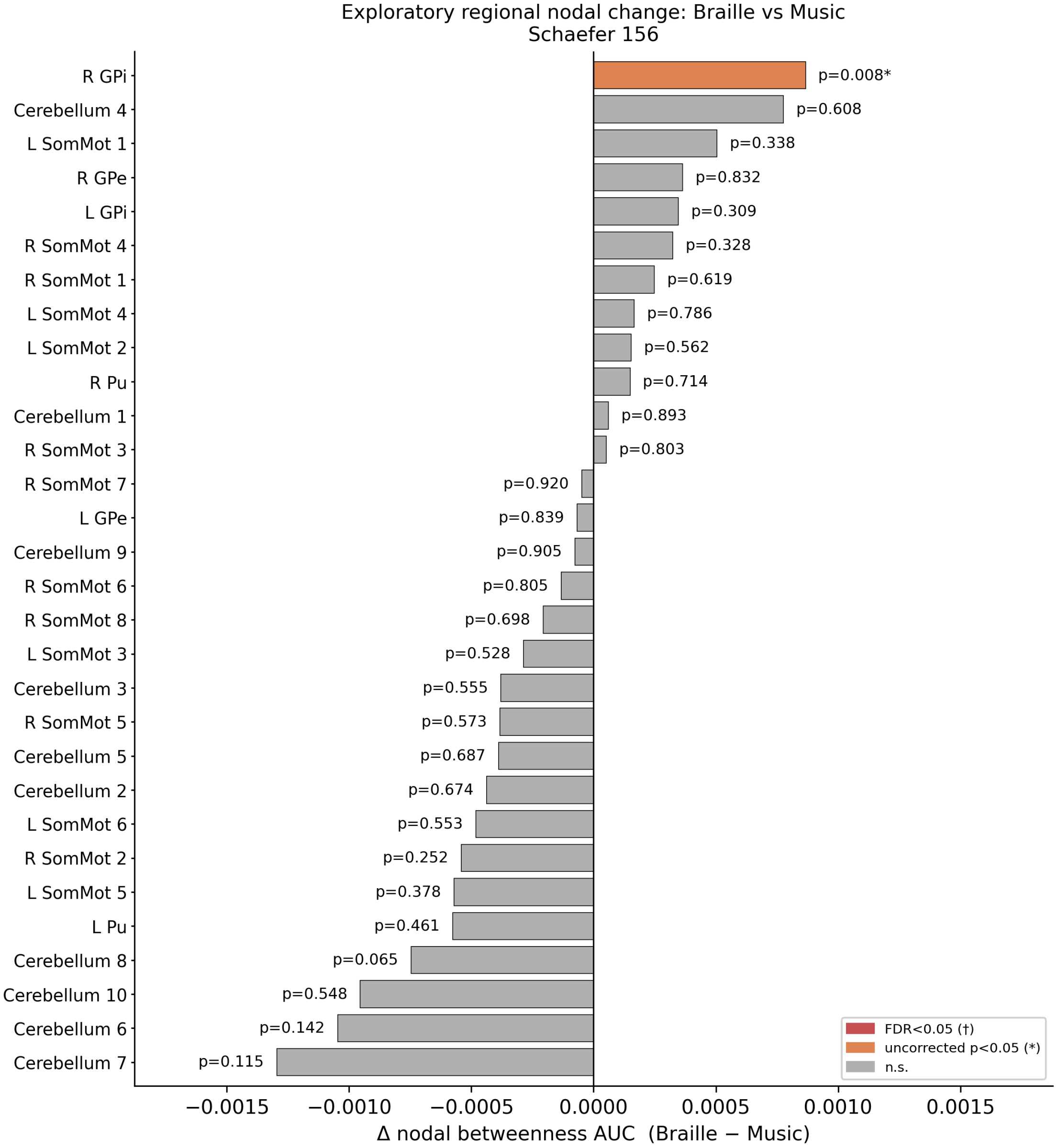


**Figure S11: Exploratory regional nodal betweenness change: Braille vs. Music (Schaefer 156).** Group difference in nodal betweenness change for the combined regional set, ordered by effect. Conventions as in Figure S9. The only nominal effect was the basal ganglia (right globus pallidus internus, $p = 0.008$), which is consistent with the two skills engaging distinct circuits.

### Supplemental File 8: Exploratory Regional Analyses (Schaefer 256)

| **Comparison** | **System** | $n$ **nodes** | $\Delta$ | **Welch** $t$ | **perm** $p$ | **FDR** $q$ |
| --- | --- | --- | --- | --- | --- | --- |
| Music vs. Control | Basal ganglia | 6 | $+5.1 \times 10^{-5}$ | 0.46 | 0.676 | 0.676 |
| Music vs. Control | Cerebellum | 10 | $+1.7 \times 10^{-4}$ | 0.78 | 0.499 | 0.676 |
| Braille vs. Control | Somatomotor | 35 | $-6.6 \times 10^{-5}$ | $-0.56$ | 0.595 | 0.595 |
| Braille vs. Music | Basal ganglia | 6 | $+1.5 \times 10^{-4}$ | 0.82 | 0.383 | 0.575 |
| Braille vs. Music | Cerebellum | 10 | $-3.4 \times 10^{-4}$ | $-1.49$ | 0.191 | 0.572 |
| Braille vs. Music | Somatomotor | 35 | $-6.3 \times 10^{-5}$ | $-0.54$ | 0.627 | 0.627 |

**Table S4: Network-level summary of exploratory regional analyses.** For each regional system, nodal betweenness change (AUC, TP6 - TP2) was averaged across all constituent nodes to produce one value per participant, which was then compared between groups with permutation tests. $\Delta$ is the group difference (first-named group minus second). $q$ values are Benjamini-Hochberg corrected within each comparison. No system differed significantly between groups.

| **Comparison** | **ROI** | $\Delta$ | **Uncorr.** $p$ | **FDR** $q$ |
| --- | --- | --- | --- | --- |
| *Music vs. Control* (basal ganglia + cerebellum, 16 ROIs) | | | | |
| | R Globus Pallidus int. | $-6.01 \times 10^{-4}$ | 0.010 | 0.163 |
| *Braille vs. Control* (somatomotor, 35 ROIs) | | | | |
| | L Somatomotor 7 | $+2.32 \times 10^{-3}$ | 0.019 | 0.658 |
| *Braille vs. Music* (combined set, 51 ROIs) | | | | |
| | R Somatomotor 2 | $+1.35 \times 10^{-3}$ | 0.011 | 0.343 |
| | R Globus Pallidus int. | $+5.26 \times 10^{-4}$ | 0.017 | 0.343 |
| | L Somatomotor 2 | $+3.91 \times 10^{-4}$ | 0.020 | 0.343 |

**Table S5: Exploratory regional analysis of longitudinal nodal betweenness change (Schaefer 256).** For each comparison, ROIs that reached an uncorrected threshold of $p < 0.05$ are shown, with the group difference ($\Delta$), uncorrected permutation $p$, and FDR-corrected $q$ across the regional set. Positive $\Delta$ indicates greater change in the first-named group. ROIs were defined from prior learning literature (Music: basal ganglia and cerebellum; Braille: somatomotor network); no ROI survived FDR correction.

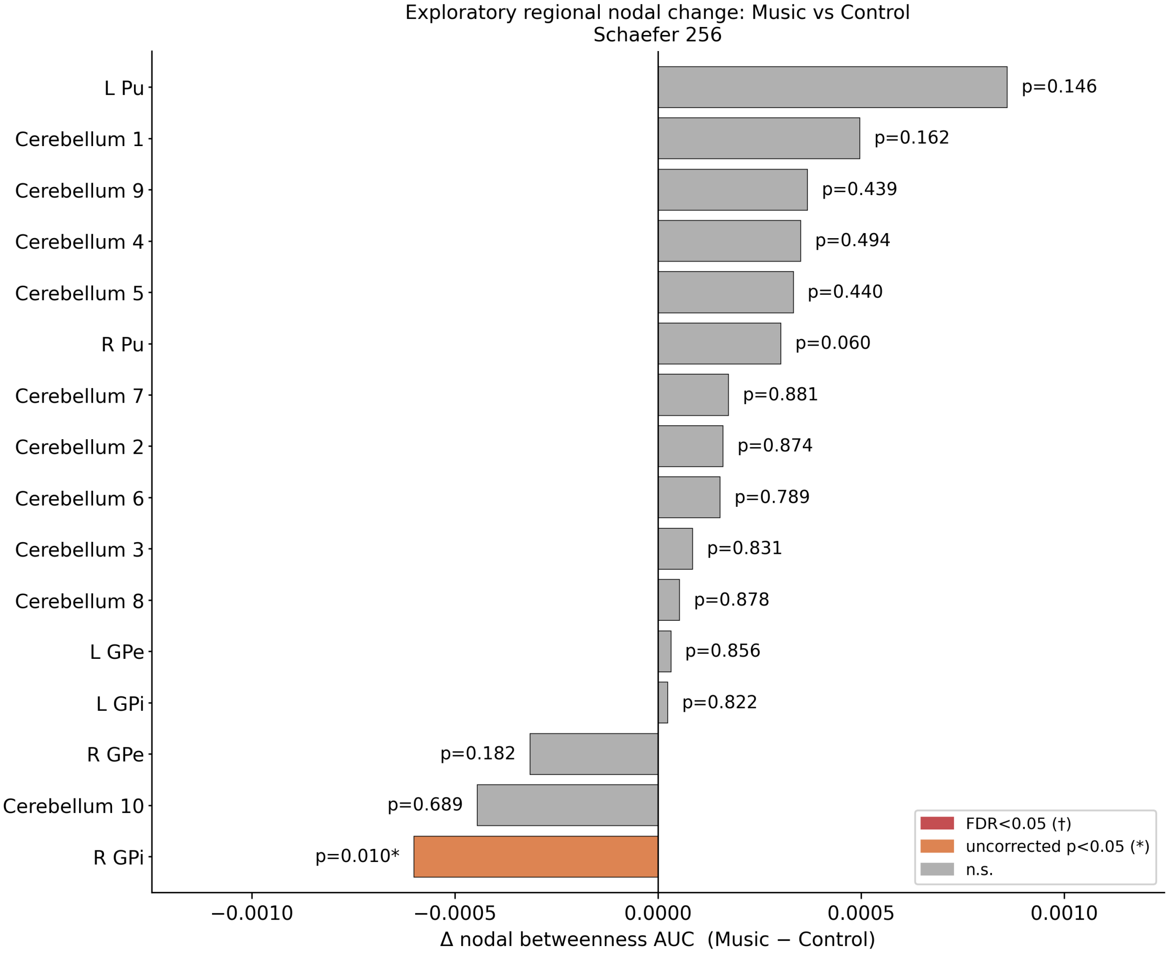


**Figure S12: Exploratory regional nodal betweenness change: Music vs. Control (Schaefer 256).** Group difference in nodal betweenness change (AUC, TP6 - TP2) for each regional Music ROI (basal ganglia and cerebellum), ordered by effect. Bars are colored by significance (orange: uncorrected $p < 0.05$; grey: non-significant). Values alongside bars show the uncorrected permutation $p$. The right globus pallidus internus shows the strongest effect ($p = 0.010$). No ROI survived FDR correction.

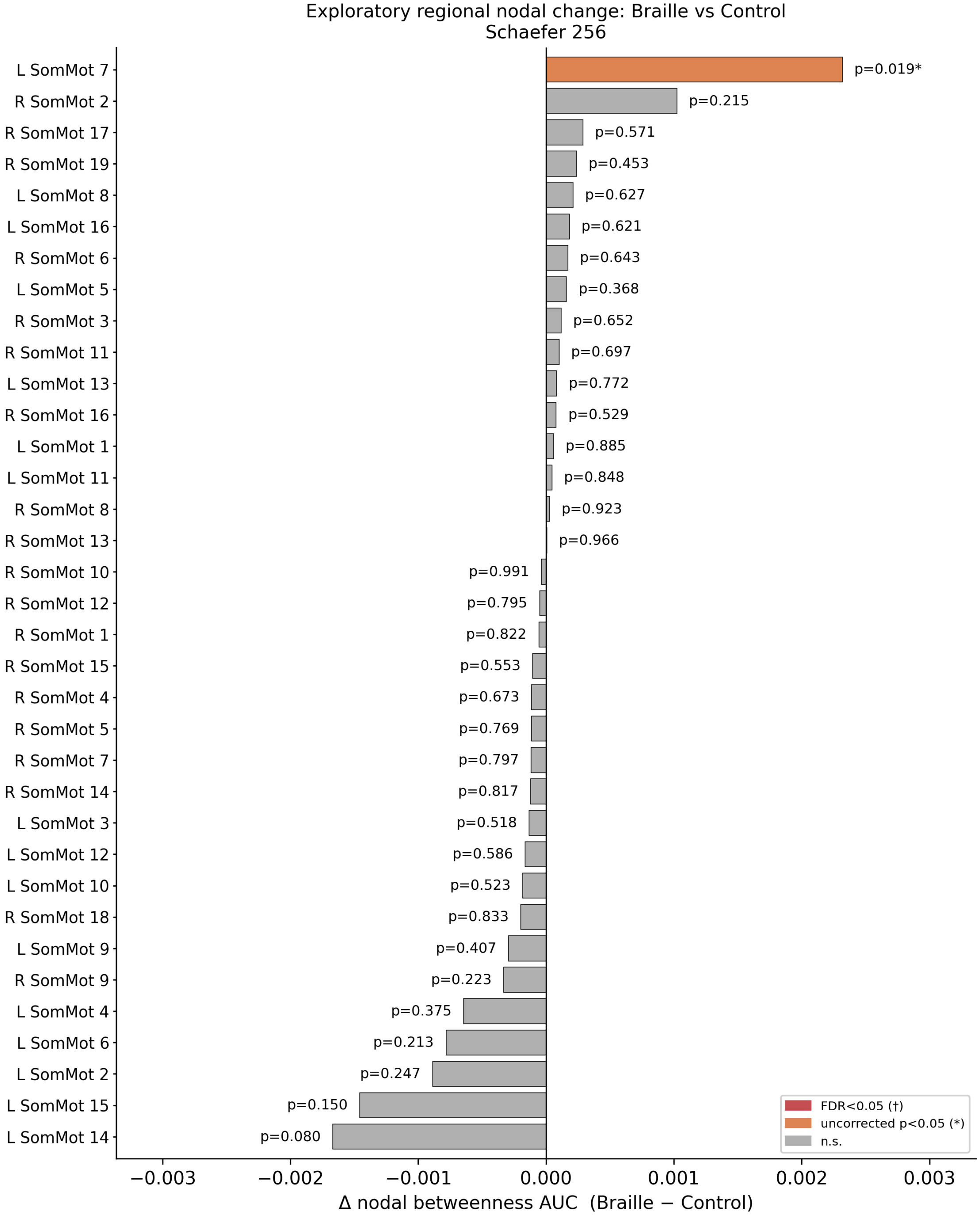


**Figure S13: Exploratory regional nodal betweenness change: Braille vs. Control (Schaefer 256).** Group difference in nodal betweenness change for somatomotor ROIs, ordered by effect. Conventions as in Figure S12. The strongest effect localizes to left somatomotor cortex (L SomMot 7, $p = 0.019$). No ROI survived FDR correction.

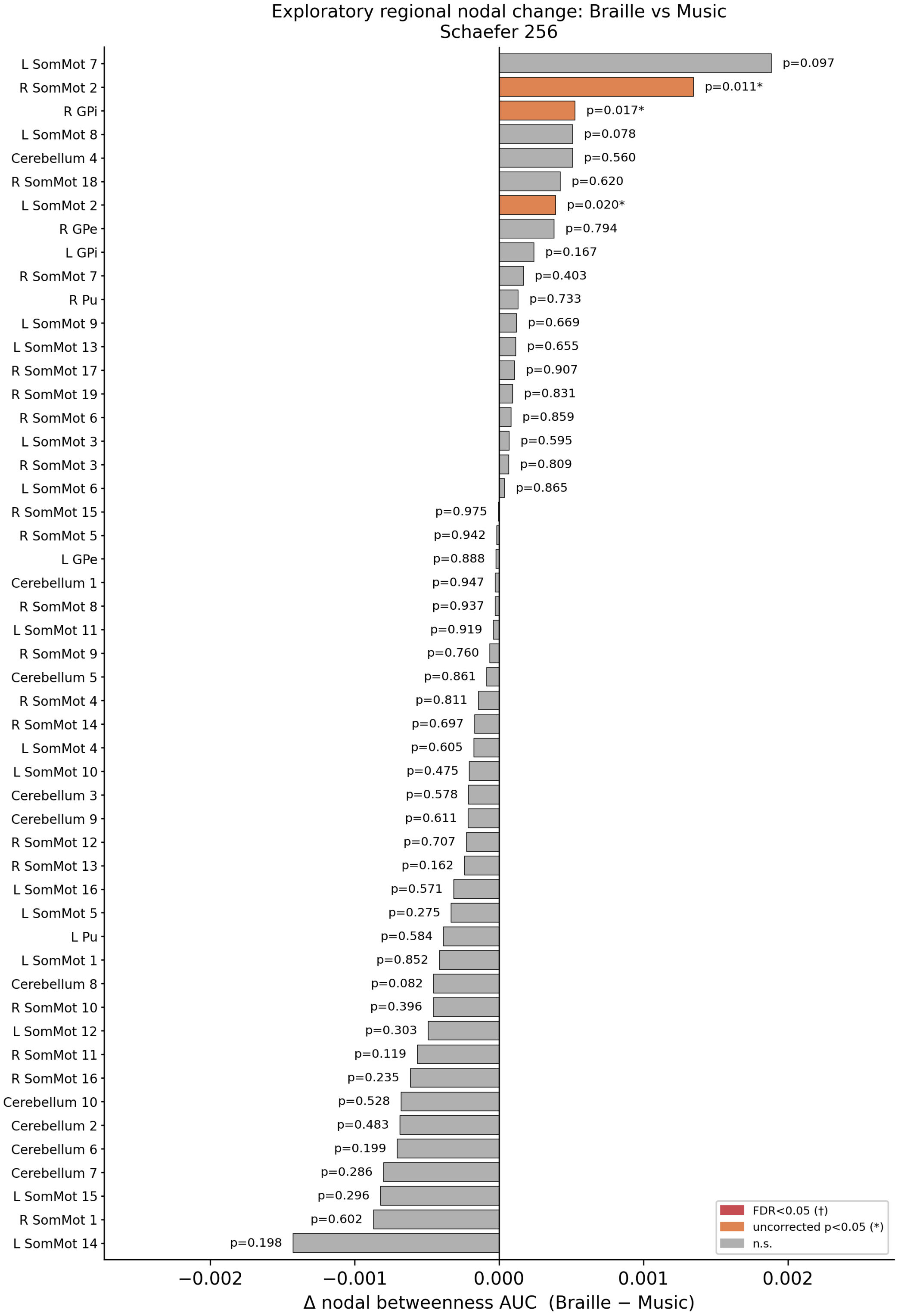


**Figure S14: Exploratory regional nodal betweenness change: Braille vs. Music (Schaefer 256).** Group difference in nodal betweenness change for the combined regional set, ordered by effect. Conventions as in Figure S12. Nominal effects lie in both somatomotor cortex (R SomMot 2, $p = 0.011$; L SomMot 2, $p = 0.020$) and basal ganglia (right globus pallidus internus, $p = 0.017$), consistent with the two skills engaging distinct circuits.

### Supplemental File 9: Brain-Behavioral Correlation Heatmap

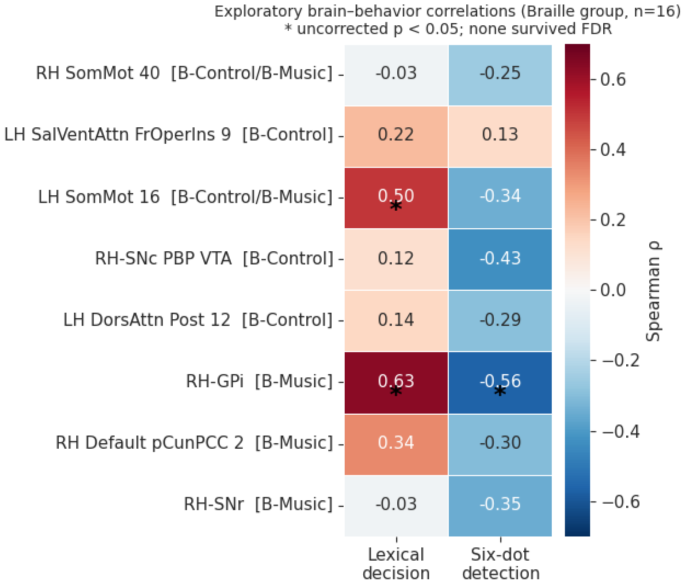


**Figure S15: Exploratory brain–behavior correlation matrix (Braille group, n = 16).** Spearman $\rho$ between longitudinal nodal betweenness change (TP6 - TP2) and behavioral accuracy change (ses-4 - ses-0) for all eight unique ROIs (chosen from the top five nominal nodes of the Braille vs. Control and Braille vs. Music comparisons, as indicated in brackets) against the lexical decision and six-dot detection conditions (columns). Warm colors indicate positive correlations, and cool colors indicate negative correlations. Asterisks represent uncorrected $p < 0.05$.
